# Deep learning-enabled tracking of fungal life cycles reveals size regulation during dormancy-proliferation transitions

**DOI:** 10.64898/2026.11.30.770013

**Authors:** Sandhya Neupane, Vatsalkumar D Patel, Susmita Gaire, Maria I. Higuita-Aguirre, Benjamin D. Rose, Kevin Garcia, Tika B. Adhikari, Orlando Argüello-Miranda

## Abstract

The life cycle of biomedical and agriculturally relevant filamentous fungi involves hard-to-track transitions between proliferative and dormant states. Whether dormancy-proliferation transitions follow common patterns across fungal species remains unclear. Here, we compared fungal life-cycle transitions in the ascomycete pathogens *Verticillium dahliae*, *Colletotrichum acutatum*, and *Neopestalotiopsis rosae* combining generative and computer vision algorithms with high-aspect-ratio microfluidic devices. Morphological features such as filaments, branching, septa, tips, crossings, and spores were detected using label-free ensemble deep learning segmentation. Tracking of fungal filament networks was done by first tracking filament tips, or tip-guided filament tracking (TGFT), to resolve complex filamentous growth. We found that spore size increased during dormancy-germination transitions across species, while the kinetics of the germination-to-proliferation transition varied widely, including microcycle conidiation under rich-nutrient conditions. Hyphal thickness modulation was a shared response to starvation during the proliferation-dormancy transition, while differentiation after nutrient depletion was species-specific. Our results quantitatively show size regulation in germinating spores and stressed hyphae, which could be a conserved strategy to undergo dormancy-proliferation transitions in filamentous fungi. Our code is available as the Python package FilaAI, which has been tested on other clinically, forestry, and agriculturally relevant species, including *Ustilago maydis*, *Hebeloma cylindrosporum*, *Botrytis cinerea*, and *Cryptococcus neoformans*.

## Introduction

Fungal life cycle transitions between dormant states, such as spores, and proliferative states, such as filamentous growth, define ecological relationships with bacteria, plants, mammals and host-pathogen interactions (Meritxell *et al*., 2018; Gimeno *et al*., 2021; Grabka *et al*., 2022; Kelliher *et al*., 2024), as well as the design of industrial fermentations (Barry *et al*., 2009). Although dormancy-proliferation transitions seem to share developmental patterns (d’Enfert, 1997; Seekles, 2023), such as spore swelling (Alonso *et al*., 2023), their conservation across species remains unclear, in part, because quantitatively studying fungal life cycles requires tracking across dramatic morphological changes from single spores to complex filament networks with diverse landmark structures.

The life cycle of most filamentous fungal organisms begins when stress-resistant sexual or asexual spores germinate in response to nutritional or developmental signals. Spores produce germination tubes that develop into filaments called hyphae (Prosser and Trinci, 1979; Money, 2025), creating a germling that grows at the hyphal tips or apically (Trinci, 1974; Edelstein, 1982; Koch, 1982). Growing hyphae undergo lateral or apical branching to produce networks called mycelium (Mark *et al*., 2017). However, in some species mycelial growth can be suppressed by undergoing microcycle conidiation, in which spores directly produce more spores (Anderson *et al*., 1978; Jung *et al*., 2014), or by undergoing differentiation from germination tubes into infectious structures, such as appressoria, before producing mycelium (Deising *et al*., 2000; Hariharan *et al*., 2025), or by undergoing stress-driven differentiation of hyphal tips into spore bearing structures, such as conidiophores in ascomycetes, completing the asexual life cycle (Steyaert *et al*., 2010; Baltussen *et al*., 2019).

Quantitative detection of fungal life cycles has been approached using image segmentation methods often limited by the need of user pre-defined inputs including manual tracing (Riquelme *et al*., 1998), adaptive thresholding (Sánchez-Orellana *et al*., 2019), edge detection (Sten *et al*., 2024), skeletonization (Cardini *et al*., 2020), image warping, watershed or graph theory applications (Inglis and Gray, 2001; Ulzurrun *et al*., 2015), and semi-supervised machine learning (Tahir *et al*., 2018). These limitations can be overcome by deep learning algorithms for image segmentation trained on human-labeled datasets, or ground truth (Tajbakhsh *et al*., 2016; Falk *et al*., 2019; Stringer *et al*., 2021). Deep learning models based on convolutional neural networks have been used for fungal detection in macro- and micrographs by calculating the probability that each image pixel belongs to a fungal structure and assigning different indexes to different structures, known as instance segmentation (Hung *et al*., 2020). Deep learning tools for fungal micrograph analysis include the quantification of arbuscular mycorrhizal interactions with roots (Evangelisti *et al*., 2021), the detection and classification of macroscopic fungal structures (Picek *et al*., 2022), the detection of species-specific fungal features (Ma *et al*., 2021), the analysis of specific life cycle transitions (Brunk *et al*., 2018), and the automated segmentation of fungal images in large datasets (Praetorius *et al*., 2025).

Fungal growth tracking has been approached using ImageJ-based tools that process proliferation one frame at a time (Barry *et al*., 2009), or with skeletonization- and graph-theory-based methods focused on network mapping (Ulzurrun *et al*., 2015; Madrigal *et al*., 2025). However, most approaches struggle with morphologically complex life cycle stages and structures, especially filament branching and crossings, and artifacts such as dust particles, debris, and variable illumination (Lübbehüsen *et al*., 2003; Ahamed and Vermette, 2009). Although staining cellular structures or engineering fluorescent fungal strains can solve detection (Christiansen *et al*., 2018; Evangelisti *et al*., 2021), tracking live fungal growth is incompatible with destructive staining and can require high sampling rates, correcting drifts in the field of view, high optical contrast between the fungi and the background and processing mycelium-scale or hyphal filament features separately (Ulzurrun *et al*., 2015; Cardini *et al*., 2020). Some of these needs can be met by using microfluidic devices to confine fungal growth in focus for imaging (Baranger *et al*., 2020; Richter *et al*., 2022); however, tracking fungal life cycle transitions remains a complex problem, and in some cases crowdsourcing manual analysis is the only solution (Hopke *et al*., 2021).

In this work, we tracked life-cycle transitions in living filamentous fungi using a combination of Cellpose and Omnipose deep learning image segmentation (Cutler *et al*., 2022; Pachitariu and Stringer, 2022), generative frame interpolation using FILM (Reda *et al*., 2022), and tip-guided tracking of filaments (TGTF). We quantitatively compared transitions in and out of dormant and proliferative states in three independently evolved plant-pathogenic lineages or orders within the Sordariomycetes class: *Colletotrichum acutatum*, *Verticillium dahliae*, and *Neopestalotiopsis rosae*. We found that, although the morphodynamics of apical growth differed, spore volume increased before filamentous growth and hyphal thickness contracted before starvation-driven dormancy across species, suggesting size regulation as a conserved strategy for dormancy-proliferation transitions in filamentous fungi. Our open-source computational package, FILAI, provides a blueprint for multimodal segmentation and tracking of live fungal structures.

## Results

### High-aspect-ratio microfluidic devices enable multispecies characterization of dormancy-proliferation transitions in fungal organisms

Several fungal organisms have been cultured under physiologically compatible conditions in very different three-dimensionally constrained spaces (Baranger *et al*., 2020; Itani *et al*., 2023). These results imply that high-aspect-ratio microfluidic devices could be a generalist approach for imaging the growth of multiple fungal species under controlled conditions. To test this hypothesis, we designed a protocol to image fungal life cycle transitions using high-aspect-ratio microfluidic devices (Hung *et al*., 2005). Isolated asexual spores, or conidia, from multiple species were loaded into microfluidic devices following (Kennedy *et al*., 2025a) and exposed to an isobaric flow of rich medium (Super Optimal broth with Catabolite repression (SOC)).

Under these conditions, we triggered germination in the ascomycete plant pathogens *C. acutatum* **(Fig 1 A),** *V. dahliae* **(Fig 1 B)**, and *N. rosae* **(Fig 1 C)** that have similar sporulation strategies but different ecological niches. Germination success rates, defined as the percentage of spores that reached filamentous growth, exceeded 84 ± 3 % (n > 3, **S Video 1**). We confirmed that the same experimental setup could image evolutionarily distant species, such as the ectomycorrhizal basidiomycete *Hebeloma cylindrosporum* **(S Fig 1 A),** the basidiomycete *Ustilago maydis* **(S Fig 1 B, C)**, and the ascomycete *Botrytis cinerea* **(S Fig 1 D)**.

**Figure 1.**
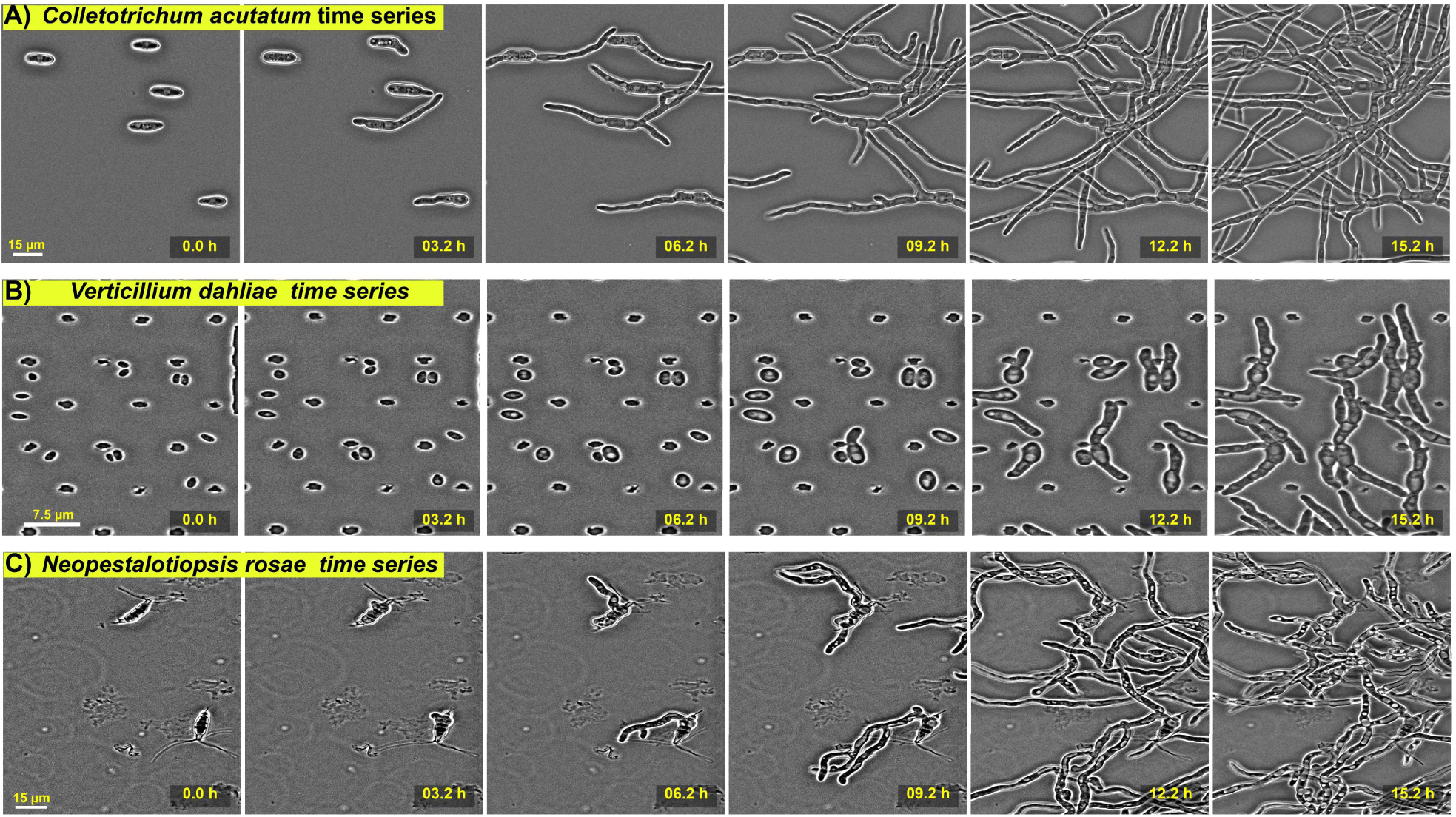
Live time-lapse microscopy of fungal spore germination and proliferative growth in high-aspect-ratio microfluidic devices. **(A–C)** Representative phase-contrast time series showing spore germination and proliferative hyphal growth in three pathogenic fungal species under isobaric flow of rich medium. **(A)** *Colletotrichum acutatum* mitotic spores (conidia) germination and filamentous growth. **(B)** *Verticillium dahliae* conidia germination and filamentous growth. **(C)** *Neopestalotiopsis rosae* conidia germination and filamentous growth. Bottom labels = hours. See S Video 1.

We concluded that high-aspect-ratio microfluidic devices are a generalist approach for imaging lifecycle transitions across evolutionarily distant fungi. We focused on comparing dormancy-proliferation transitions in *C. acutatum*, *V. dahliae*, and *N. rosae*.

### Ensemble deep learning segmentation enables detection of fungal morphology across life cycle stages

Characterizing fungal life cycle transitions requires detecting features such as filaments, septa, branching, crossings, and spores. Fluorescent staining and genetically encoded fluorescent sensors can label such structures, but these approaches can be phototoxic or require genetic engineering (Heller *et al*., 2012; Christiansen *et al*., 2018; Muñoz *et al*., 2021). To overcome these limitations, we designed a label-free ensemble image segmentation approach combining Cellpose and Omnipose algorithms (Stringer *et al*., 2021; Cutler *et al*., 2022; Pachitariu and Stringer, 2022). We created a multi-species dataset of phase-contrast micrographs of life cycle transitions and structures under multiple microfluidic and nutritional conditions (DRYAD: 0000, **S Fig 2 A-D**). Using manually labelled images, Cellpose models were trained to detect structures that could be represented by centroids (structures with a morphological solidity or roundness (Gonzalez and Woods, 2017) higher than 0.9), such as hyphal tips (**Fig 2 A, S Fig 2 E**), branching points (**Fig 2 B; S Fig 2 F**), crossings points (**Fig 2 C; S Fig 2 G**), appressoria (**Fig 2 D; S Fig 2 H**), conidia (**Fig 2 E; S Fig 2 I**), or conidiophores (**Fig 2 F; S Fig 2 J**). By contrast, Omnipose models were trained on structures that could be represented by linear skeletons (structures with solidity lower than 0.9, such as hyphal filaments, germlings and mycelium) (**Fig 2 G; S Fig 2 L**).

**Figure 2.**
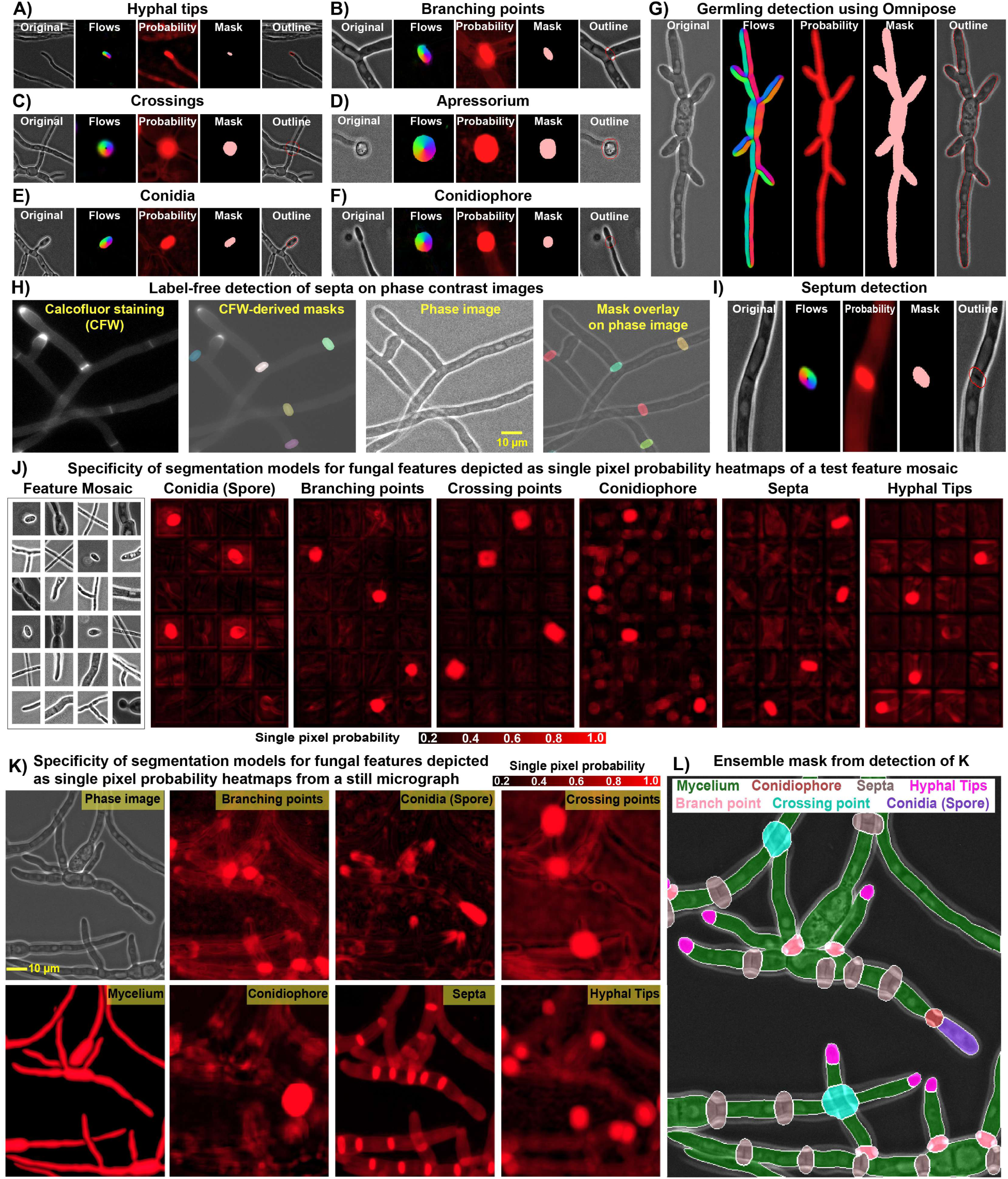
Label-free ensemble detection of fungal morphological features combining Cellpose and Omnipose models. **(A–F)** Representative concatenated images of Cellpose-segmented morphological features from phase contrast (original) as judged by pixel flows (Flows), single-pixel probability (Probability), mask, and mask outline overlaid on phase contrast (Outline): **(A)** hyphal tips, **(B)** branching points, (**C)** hyphal crossings, **(D)** appressorium, **(E)** conidia, **(F)** conidiophores. **(G)** Representative concatenated images of an Omnipose-segmented germling from phase contrast (original) as judged by pixel flows (Flows), single-pixel probability (Probability), mask, and mask outline overlaid on phase contrast (Outline). **(H)** Representative workflow of calcofluor white (CFW) staining of living hyphal filaments to produce the training dataset for label-free detection of septa in phase-contrast images. Left to right: CFW staining highlighting septa and tips; segmentation masks derived from fluorescence septa and excluding tips; original corresponding phase-contrast input; and predicted septa masks overlaid on the phase-contrast image. **(I)** Representative concatenated images of a label-free Cellpose-segmented septum from phase contrast (original) as judged by pixel flows (Flows), single-pixel probability (Probability), mask, and mask outline overlaid on phase contrast (Outline). **(J)** Representative evaluation of model specificity using a fungal feature mosaic. Left to right: mosaic and single-pixel probability heatmaps for feature-specific models (conidia/spores, branching points, crossing points, conidiophores, septa, and hyphal tips). **(K)** Representative feature detection probability heatmaps for a phase-contrast micrograph. Top row left to right: input image and detections for branching points, conidia (spores), and crossing points. Bottom row: detections for mycelium, conidiophores, septa, and hyphal tips. **(L)** Ensemble detection integrating outputs from all feature-specific models on a phase-contrast image, including mycelium (green), conidiophores (beige), septa (light brown), hyphal tips (pink), branching points (light red), crossing points (cyan), and conidia (purple). Heatmaps: intensity scaled from 0 to 1; bright red indicates high-probability detection.

To label-free detect septa, which are often not evident without dyes, we created an image dataset of living mycelium directly stained with calcofluor white (CFW) (Hageage and Harrington, 1984). Because CFW stained septa, hyphal tips, spores, and future branching sites in living hyphae (**S Fig 2 M**), we used a semi-automatic septa-labeling pipeline that excluded other structures **(S Fig 2 N)**. The septa masks generated from fluorescent staining were overlaid on phase images (**Fig 2 H**) and a Cellpose model was trained to directly identify septa on living mycelium, bypassing the need for staining (**Fig 2 I**).

The segmentation models were iteratively trained on human-labeled images until achieving at least 90 % average precision (AP) on validation datasets not included during training (DRYAD: 0000**, S Table 1**), and on testing mosaic images to confirm the specificity of each model by visualizing single-pixel probability heatmaps (**Fig 2 J**), and on micrographs containing multiple structures and life cycle stages (**Fig 2 K**). Combining the segmentation results from each model created an ensemble mask for each micrograph showing the presence and number of life cycle stages or morphological features (**Fig 2 L**). This approach applied to evolutionarily distant fungi such as *U. maydis* **(S Fig 2 O)**, *C. neoformans* **(S Fig 2 P),** *H. cylindrosporum* **(S Fig 2 Q)**, and *B. cinerea* **(S Fig 2 R)**.

We concluded that an ensemble segmentation approach was sufficient to simultaneously identify multiple morphological features and life cycle stages in fungal micrographs.

### Tip-guided filament tracking captures complex life cycle transitions in filamentous fungi

Tracking fungal morphology across life cycle stages is challenging because single spores can grow into mycelium with branching and crossings (Sten *et al*., 2024). To overcome this challenge, we initially tracked Omnipose segmentations directly **(S Fig 1 A)** but found that although complex morphologies segmented well **(S Fig 1 B-C)** and single germlings could be tracked when growing in isolation **(S Fig 3 D)**, even extensively trained Omnipose models suffered from inconsistent results at high filament densities **(S Fig 3 E)** and complex crossings **(S Fig 3 F)**. To solve this problem, we tracked hyphal tips by mask overlap, creating *tip tracks* as templates to correct Omnipose segmentations. To ensure consecutive tip masks overlapped, we (1) re-trained the tip segmentation model to enlarge the masks **(Fig 3 A, S Fig 3 G)**, focusing on tips running through crossings **(Fig 3 B, S Fig 3 H)** or contacting other filaments **(Fig 3 C, S Fig 3 I)**, and (2) used the FIEST algorithm (Kennedy *et al*., 2025b) applying Frame Interpolation for Large Motion (FILM) (Reda *et al*., 2022) to generatively augment sampling rates **(S Video 2)**.

**Figure 3.**
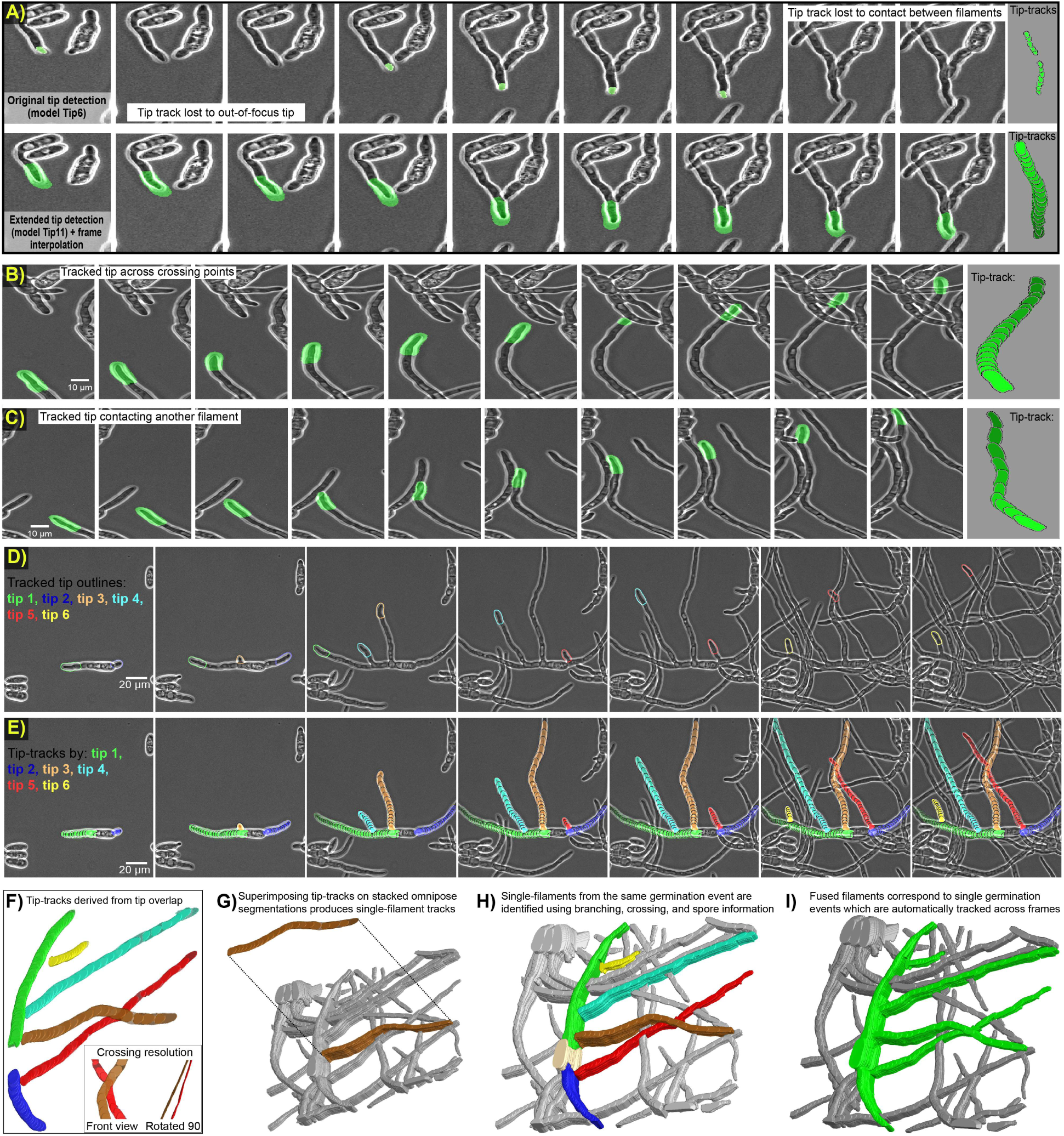
Mycelial network formation tracking using Tip-Guided Filament Tracking (TGFT). **(A)** Representative concatenated micrographs of a *C. acutatum* hyphal tip during germination showing how overlap between tip masks can be improved for tracking purposes by retraining a model for tip detection **(Tip6, top)** to extend the area detected as the hyphal tip **(Tip11, bottom)**; **S video 2**. (**B-C**) Concatenated micrographs of representative *C. acutatum* tips during germination showing tip masks (green) and tip-tracks (last panel) **(B)** across crossings and **(C)** alongside another filament. **(D-E)** Concatenated micrographs of *C. acutatum* microfluidic cultures during germination showing representative tip-tracks overlaid on phase contrast images as **(D)** color-coded tracked single mask outlines or **(E)** tip-tracks composed of overlapping tip masks. **(F-I)** Simplified schematic of Tip-Guided Filament Tracking (TGFT) using a representative filamentous germling. **(F)** Color-coded three-dimensional visualization of the tip-tracks in **E**; inlet: the separation of the tip-tracks on the time axis automatically resolves crossings between two filaments. **(G)** To identify all pixels belonging to one filament in the time series, each tip-track is superimposed on a stack of Omnipose segmentations to carve out a volume containing all the masks that should be allocated to a single filament in the time series. **(H)** Using information from branching points, crossing points, and spore detections, filaments belonging to the same germling (spore) are identified and **(I)** given the same mask index. **S video 3**

Tip-Guided Filament Tracking (TGFT) resolved crossing points because although filaments and tips can overlap in single frames (**Fig 3 D**), the *tip-tracks* seldom overlap if they are represented as a 3D tensor in space and time (**Fig 3 E, F)**. TGFT used each tip-track to carve out volumes created by stacking all Omnipose mycelium segmentations along the time axis **(Fig 3 G)**. Each carved volume was given the index of the corresponding tip-track, automatically labeling filaments in each frame **(Fig 3 H)**. Volumes were connected to their corresponding germling if (detailed explanation in **S Fig 3 J & S Video 3)** (1) the first detection of a tip-track overlapped with a spore detection, (2) the first detection of a tip-track overlapped with a branching point detection, and (3) crossing points were solved by using tip-tracks to distinguish filament order. Connecting all volumes belonging to the same germling in the stacked Omnipose segmentations generated tracking across germination and hyphal growth even as the mycelium increased in complexity **(Fig 3 I)**. Correct assignment of filaments using tip-guided tracking had a success rate, measured by average precision (AP), of 90 ± 3 % in comparison to human-labeled time series (n > 3); crossing resolution using tip-tracks had an AP of 88 ± 7 % as judged by using *C. acutatum*, *V. dahliae*, and *N. rosae* time series compared against human-labeled data (n > 3).

We concluded that complex filamentous fungal life cycle transitions could be tracked using TGFT.

### Spore size increase is consistent across species during germination

Using TGFT, we compared germination kinetics in *C. acutatum*, *V. dahliae,* and *N. rosae* by exposing starvation-induced conidia to rich medium and trigger filamentous growth. Spore morphology was assessed using: (1) shape measurements such as size or circularity and (2) pixel structure descriptors such as Haralick features (i.e., pixel homogeneity, correlation) or standard deviation of pixel values. *N. rosae* appendages were ignored.

We found that fungal spores significantly differed in volume **(Fig 4 A, B)**, but other size **(S Fig 4 A orange)**, morphology **(S Fig 4 A blue),** and pixel heterogeneity **(S Fig 4 A yellow)** descriptors did not significantly distinguish between all species. Spores were ellipsoidal as judged by eccentricity, where an ellipse equals one and a perfect circle zero **(Fig 4 C)**, and other alternative circularity descriptors **(S Fig 4 B, blue)**. Among spore pixel heterogeneity descriptors, *N. rosae* consistently showed higher intensity and standard deviation (STDV) of the pixels at the spore periphery **(Fig 4 D; S Fig 4 B, blue)**.

**Figure 4.**
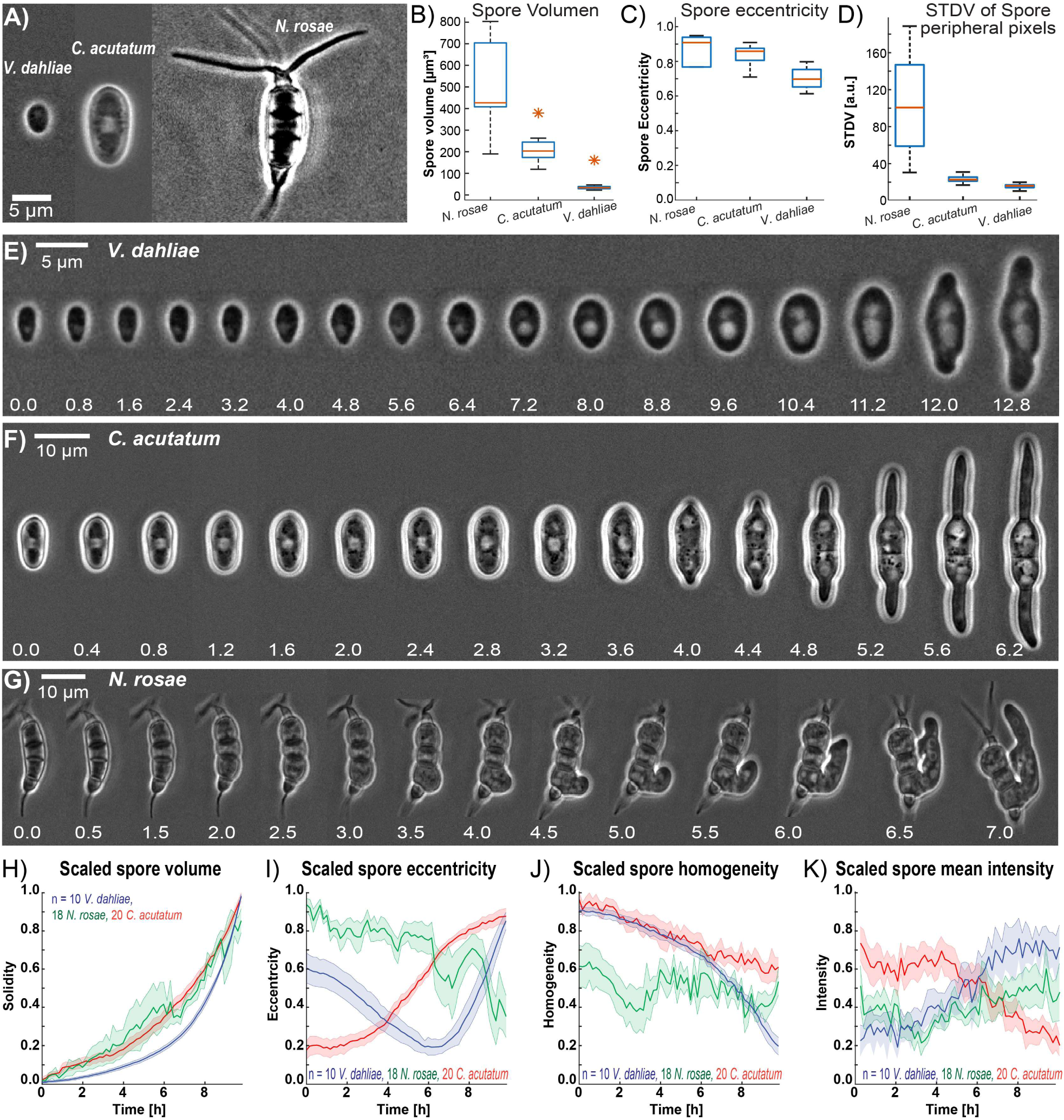
Spore size increase is consistent across species during germination but other morphological dynamics are species-specific. **(A)** Representative concatenated micrographs of *V. dahliae, C. acutatum,* and *N. rosae* conidia. **(B-D)** Box plot comparison of spore features based on spore masks: spore volume **(B)**, spore eccentricity **(C)**, and standard deviation of pixels at the spore’s periphery **(D)**. **(E-G)** Concatenated micrographs with computationally aligned *V. dahliae* **(E)***, C. acutatum* **(F)**, and *N. rosae* **(G)** spores during germination in response to rich medium. Bottom labels = hours **S Video 4. (H-K)** Scaled average time series for spore volume **(H)**, eccentricity **(I)**, pixel homogeneity **(J)**, and phase contrast/refractivity mean intensity **(K)** during germination in response to rich medium. Solid lines with shaded area = average ± 95 % confidence intervals. Box plots display data from biological replicates (n > 3); central mark, median; box bottom and top limits, 25th and 75th percentiles; whiskers, most extreme non-outlier values; Asterisks = p > 0.05 by Kolmogorov-Smirnov test, n >3.

To compare germination kinetics across species, we followed individual spores as germination tubes developed and scaled measurements between 0 and 1 using the min and max values during the first 10 hours. Germination was accompanied by a general increase in volume and species-specific geometric changes **(Fig 4 E, F, G)**. Volume increase followed similar kinetics across species as judged by comparing the scaled spore volume over time **(Fig 4 H)**, which was also reflected in alternative measurements for spore size **(S Fig 4 B gray, S Video 4)**. By contrast, spore circularity varied across species through time; eccentricity slowly decayed in *N. rosae,* while rapidly increased in *C. acutatum and* oscillated in *V. dahliae* **(Fig 4 I)**, which was also reflected in alternative circularity measures **(S Fig 4 B brown)**. Species-specific germination patterns were present in pixel-structure measurements, such as pixel homogeneity **(Fig 4 J)**, mean phase contrast intensity **(Fig 4 K)** and others **(S Fig 4 B green)**. Raw unscaled data were consistent with these comparisons **(S Fig 4 C)**.

We concluded that germination was accompanied by a general increase in spore size and species-specific geometric and pixel-structure changes.

### Morphodynamics during the germination-proliferation transition differ across fungal species

To characterize the kinetics of the transition between spore germination and apical proliferation, we assessed fungal growth and tip morphodynamic features using TGFT. In rich medium, growth as measured by the average cumulative number of tips **(Fig 5 A),** branching points **(S Fig 5 A**) and septa **(S Fig 5 B**) was faster in *C. acutatum* than in *N. rosae* and *V. dahliae*.

**Figure 5.**
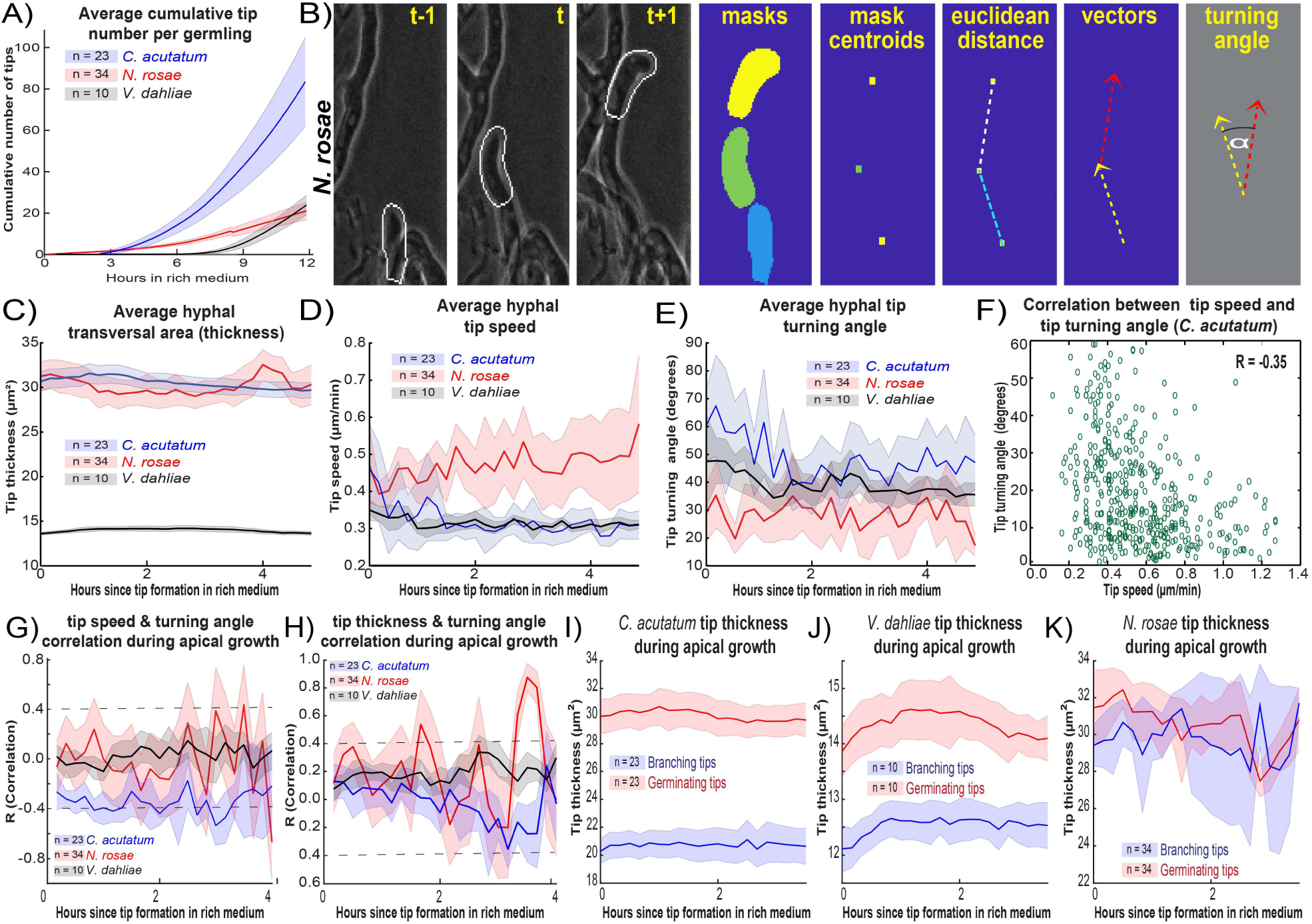
Morphodynamics during the germination-proliferation transition differ across fungal species. **(A)** Line plot showing the mean cumulative number of hyphal tips per germling after 12 hours of exposure to rich medium. (**B**) Schematic calculation of morphodynamic tip properties such as the Euclidean distance traveled by a tip mask or tip turning angle during apical growth; t = time point. **(C–E)** Mean time series aligned to the time point of tip formation in rich medium for hyphal tip features across species: hyphal transversal area or tip thickness **(C)**, tip speed **(D)**, and tip turning angle between consecutive time points **(E)**. **(F)** Representative scatter plot between tip turning angle and tip speed in *C. acutatum* 2.5 hours after tip formation. **(G-H)** Average time series correlations among tip features during apical growth: **(G)** speed versus turning angle and **(H)** thickness versus turning angle. **(I-K)** Species-specific comparisons of mean tip thickness time series during apical growth, distinguishing branching tips (blue) from germinating tips (red) in *C. acutatum* **(I)**, *V. dahliae* **(J)**, and *N. rosae* **(K)**. Solid lines with shaded area = average ± 95 % confidence intervals; n > 3. Dotted lines = 0.4 R boundaries.

To characterize growth across species, we measured tip morphodynamics: tip speed, calculated using the Euclidean distance between the centroids of two consecutive tip detections; tip turning angle (Ledoux *et al*., 2022), defined as the change in direction of the vectors described by the centroids of three consecutive tip detections (**Fig 5 B**); and hyphal tip thickness, calculated using a distance transform of the tip mask area to obtain the tip radius (**S Fig 5 C**). Tip time series were aligned to the time point of first tip detection.

Average hyphal tip thickness showed species-specific differences that remained stable under rich medium conditions, with *N. rosae* and *C. acutatum* being thicker than *V. dahliae* **(Fig. 5 C)**. *N. rosae*’s hyphal tips tended to be faster **(Fig 5 D)**. The average tip turning angle remained between 20°-80° in all species **(Fig 5 E)** and seemed inversely correlated with hyphal speed; i.e., faster *N. rosae* tips tended to have smaller turning angles (compare **Fig 5 D and E, red**).

To directly assess potential correlations among tip features, we calculated Pearson correlation coefficients (R) at each time point but, in general, only found modest R < ± 0.4 relationships. In *C. acutatum* faster tips tended to have smaller turning angles **(Fig 5 F,G; S Fig 5 D)**, while tip speed vs tip turning angle correlations oscillated around zero for *N. rosae* and *V. dahliae* **(Fig 5 G)**; by contrast, tip thickness vs turning angle **(Fig 5 H)** and tip thickness vs tip speed **(S Fig 5 E)** correlations remained, or oscillated, around zero across species. To confirm the low correlations between tip features, we used *k*-means clustering to check whether clustering in one variable would automatically cluster tip time series in another variable. Clustering according to tip features, such as thickness, did not separate other features across species **(S Fig 5 F-H)**. Further clustering according to origin into germinating tips and branching tips also failed to reveal differences in tip speed and turning angles across species **(S Fig 5 I, J)** but showed that germinating tips were thicker in *C. acutatum* and *V. dahliae* **(Fig 5 I, J)** in contrast to *N. rosae* **(Fig 5 K)**.

We concluded that the transition from germination to proliferation through apical growth followed species-specific patterns in the accumulation of tips, septa, branching, and tip morphodynamics such as hyphal thickness and tip speed.

### Hyphal thickness modulation characterizes the transition from proliferation into dormancy in response to nutritional stress

To assess species heterogeneity during a proliferation-dormancy transition, we exposed proliferating germlings to a nutrient-poor medium based on 0.6 % potassium acetate that arrests proliferation (Kennedy *et al*., 2025b). Upon exposure to poor medium, exponential proliferation stopped, as evidenced by a plateau in biomass accumulation followed by a slow resumption of growth **(S Fig 6 A)** and plateaus in the detection of new branches **(S Fig 6 B)**, septa **(S Fig 6 C)**, and tips **(S Fig 6 D)**.

To specifically measure the effect of starvation on apical growth, we tracked hyphal tips during the rich-to-poor medium transition. In all species, hyphal tips arrested and thinned after starvation before resuming growth **(Fig 6 A, B, C)**, significantly decreasing thickness in poor medium **(Fig. 6 D, F, H; S Video 5)**. Tip movement stopped after starvation and resumed in a species-specific manner, as judged by tip speed and tip turning angle dropping close to zero before growth resumption **(Fig 6 E, G, I; S Fig 6 E)**. To confirm whether poor medium determined hyphal thickness, we measured thickness, speed, and turning angle in tips born before or after poor medium onset. We found that tips born in poor medium conditions were significantly thinner across species, while differences in tip speed and turning angles were species-specific **(S Fig 6 F, G, H)**.

**Figure 6.**
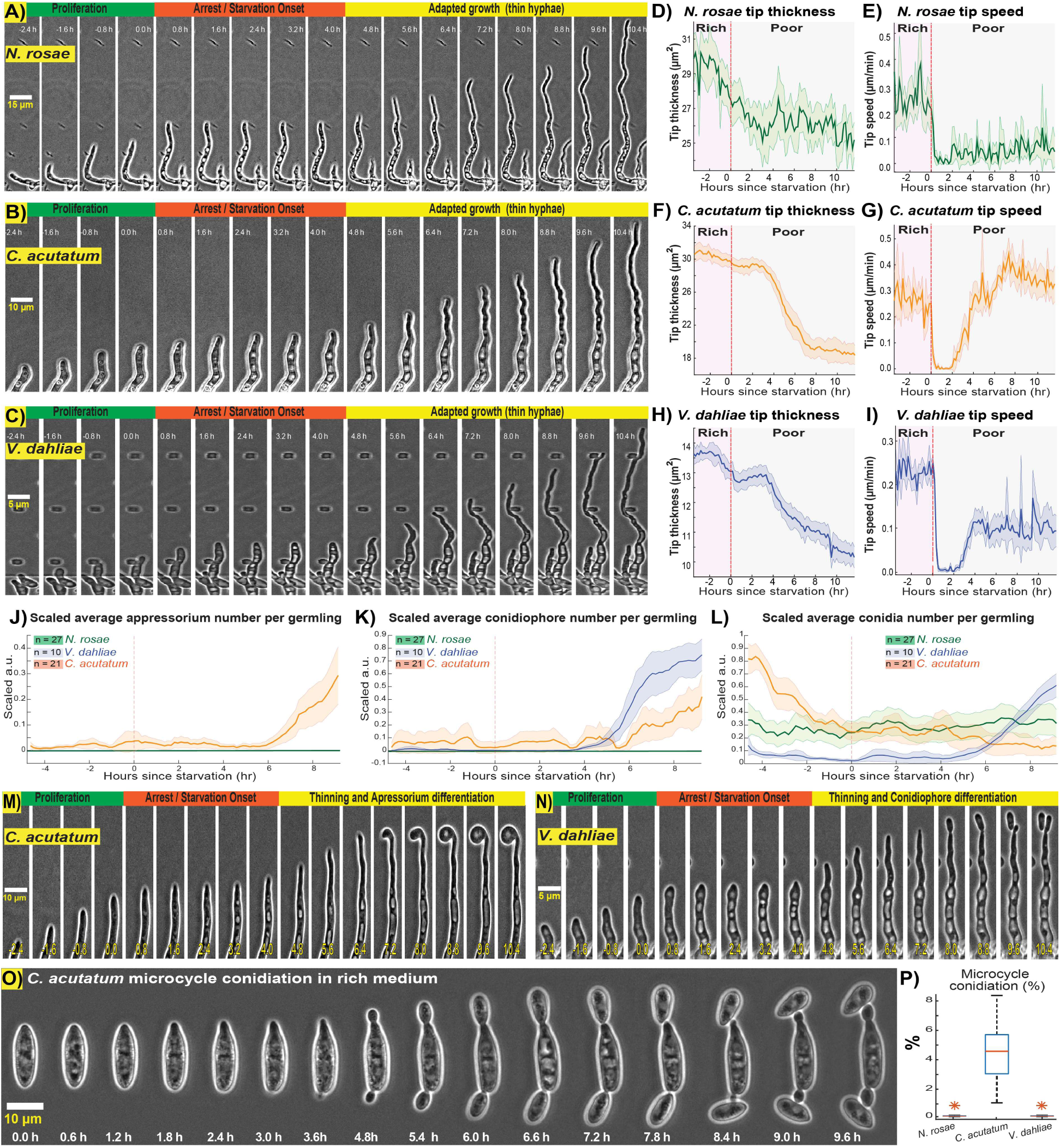
Hyphal thickness modulation and species-specific differentiation characterize the fungal proliferation-dormancy transition in response to nutritional stress. **(A-C)** Representative concatenated micrographs with computationally aligned tips during the rich-to-poor media transition in (A) *N. rosae*, (B) *C. acutatum*, and **(C)** *V. dahliae*; **S Video 5**. (**D–E)** Quantification of hyphal tip thickness **(D)** and tip speed **(E)** in *N. rosae* during the transition from nutrient-rich to nutrient-poor conditions. **(F–G)** Quantification of hyphal tip thickness **(F)** and tip speed **(G)** in *C. acutatum* during the transition from nutrient-rich to nutrient-poor conditions. **(H–I)** Quantification of hyphal tip thickness **(H)** and tip speed **(I)** in *V. dahliae* during the transition from nutrient-rich to nutrient-poor conditions. **(J–L)** Scaled average number of differentiated structures per germling for **(J)** appressorium formation, **(K)** conidiophore, and **(L)** conidia. **(M-N)** Representative concatenated and computationally aligned tip micrographs differentiating in **(M)** appressoria or **(N)** conidiophores in response to starvation across species. **(O)** Representative concatenated micrographs with a computationally aligned *C. acutatum* microcycle conidiation in rich medium. **(P)** Box plot comparison of microcycle conidiation percentage across species in rich medium. Solid lines with shaded area = average ± 95 % confidence intervals; all n > 3. Box plots display data from biological replicates (n > 3); central mark, median; box bottom and top limits, 25th and 75th percentiles; whiskers, most extreme non-outlier values; red crosses = outliers. Asterisks = p > 0.05, KS test, n >3.

After apical growth resumed with thinner hyphae, *C. acutatum* tips could partially differentiate into appressoria or conidiophores **(Fig 6 J-L, M** orange line), whereas *V. dahliae* tips could differentiate into spore-producing conidiophores **(Fig 6 J-L, N** blue line) and *N. rosae* tips remained undifferentiated **(Fig 6 J-L**, green line) or arrested irreversibly **(S Fig 6 I)**. Surprisingly, conidia detections were high for *C. acutatum* in rich medium (**Fig 6 L**, orange line). Closer examination of *C. acutatum* germination in rich medium revealed that up to 4.6 ± 1 % of spores underwent microcycle conidiation **(Fig 6 O, P; S Fig 6 J)**, bypassing filamentous growth to produce spores in nutrient-rich conditions.

We concluded that hyphal thickness modulation characterizes the transition from proliferation into dormancy in response to nutritional stress across species, whereas the decision between sporulation, irreversible arrest, appressoria formation, or microcycle conidiation was species-specific.

## Discussion

In this work, we showed that high-aspect-ratio microfluidic devices coupled with Cellpose and Omnipose ensemble segmentation are a generalist approach for imaging diverse life-cycle transitions across fungal species. Although Cellpose and Omnipose were developed for single cells, their simulated diffusion-driven segmentation approach can be applied to features described as centroids or skeletons in filamentous fungal organisms.

Tip-guided filament tracking (TGFT) can be an alternative to graph theory and skeletonization-based approaches for tracking fungal time series (Ulzurrun *et al*., 2015; Dikec *et al*., 2020; Madrigal *et al*., 2025). The main hyperparameter required for tip tracking is the percentage of overlap between tip masks from consecutive time points, which is enforced by FIEST’s use of generative frame interpolation to increase sampling rates. TGFT’s main limitations are (1) Errors will occur if the interpolated images cannot be segmented properly for tips, (2) reasonable interpolation and tracking running times require Graphics Processing Units (GPUs), and (3) it has yet to be developed for tracking 3D growth, which might offer definitive confirmation of the low correlations between tip features such as speed and thickness observed in this work **(Fig 5)**.

By tracking single spores during germination, we quantitatively showed that spore size increases before polarized growth with similar kinetics across species, a phenomenon previously reported as spore swelling in some species (d’Enfert, 1997; Alonso *et al*., 2023; Seekles, 2023) **(Fig 4 H)**. Interestingly, the yeast *Saccharomyces cerevisiae* exits from dormant states such as G1/G0/spore by increasing cell size (Kennedy *et al*., 2025b), which for G1 exit requires the dilution of Whi5, a transcription factor that represses proliferative genes (Schmoller *et al*., 2022); similar mechanisms may promote gemination in filamentous fungi.

The germination-proliferation transition differed across species in the accumulation of landmark features, like septa and branching, and tip morphodynamics, indicating species-specific strategies to respond to nutrients, as previously suggested for *C. acutatum* (Latunde-Dada, 2001; Arroyo *et al*., 2005). Studies in *Neurospora crassa* (Moore *et al*., 2020) proposed that germinating tips could be thicker than branching tips; we found that correct for *C. acutatum* and *V. dahliae*, but not for *N. rosae*, indicating that germination tube regulation differs across species **(Fig 5 I-K)**.

The transition from proliferation into starvation involved apical growth arrest and hyphal thinning across species, which can be considered morphological regulation in response to stress (Francisco *et al*., 2019). This result suggests that the biochemical mechanisms translating starvation stimuli into hyphal thickness might be conserved.

Upon sustained starvation, hyphal fate was species-specific. Although C. *Acutatum* and *N. rosae* are foliar pathogens, only *C. acutatum* differentiated apressoria, while *N. rosae* hyphae remained undifferentiated. This might reflect *C. acutatum’s* more generalist pathogen strategies (Silva *et al*., 2017; Newfeld *et al*., 2025). By contrast, *V. dahliae*, a soil-borne pathogen, favored conidiation when stress-challenged, implying a connection between sporulation propensity and a soil-borne lifestyle. Linking appressorium formation or conidiation propensity to pathogen host range or lifestyle will require further studies.

The surprising detection of microcycle conidiation in *C. acutatum* in rich medium conditions showed that this non-filamentous life cycle is not solely a response to nutritional stress stimuli, as previously proposed (Boualem *et al*., 2014; Jung *et al*., 2014).

We envision that our experimental framework could be applied to quantitatively investigate other fungal life cycle landmarks such as anastomosis (Dikec *et al*., 2020; Martínez-Galicia *et al*., 2023) and mating (Yadav *et al*., 2021). TGFT could also be applied to other filamentous systems, such as algae (Rabillé *et al*., 2019), leaf veins (Runions *et al*., 2005), plant roots (Cardini *et al*., 2020), and vasculature (Sveinsson Cepero and Shadden, 2024), and more generally, to systems that develop as growing networks with apical growth (Tero *et al*., 2010).

## Materials and Methods

### Fungal strains

Main experiments were conducted with *V. dahliae* race 1 strain Le1087 (Jonge *et al*., 2012), *C. acutatum* strain T1, and *N. rosae* strain NC20 (Adhikari et al. 2026a, 2026b). Supplementary experiments were performed with *U. maydis* SG200 and A1B1 (Kämper *et al*., 2006), the homokaryotic strain h7 of *H. cylindrosporum* Romagnesi (Debaud & Gay, 1987), and a *B. cinerea* isolate from North Carolina strawberry fields.

### Microfluidic spore germination and hyphal proliferation assays

Pure cultures of each strain were grown on potato dextrose agar (PDA; 39 g/l of distilled water; Difco Laboratory, Detroit, MI) medium supplemented with streptomycin (50 mg/l of distilled water) and ampicillin (100 mg/l of distilled water). The culture plates were incubated at room temperature (∼25°C) under a 12-h light/12-h dark photoperiod for three weeks to promote conidial production.

Conidia were harvested by scraping and resuspended in 2 % potassium acetate. The OD_600_ of the spore suspension was adjusted to 0.03 and the samples were briefly centrifuged on a benchtop centrifuge for 3 seconds to pellet any large structures. 70 µl of the top volume layer were inoculated into a Y04C (*C. acutatum, N. rosae, H. cylindrosporum, B. cirinea*) or B04A (*V. dahliae, U. maydis*) CellASIC plates with ONIX controllers using a live-cell imaging protocol described in (Kennedy *et al*., 2025a). Spore germination was triggered by exposure to a rich medium, Super Optimal broth with Catabolite repression medium (SOC, Thermofisher 15544034) diluted 1:3 with sterile distilled water and delivered at 0.6 psi / 8.3 kPa isobaric flow rate at 25 °C. In experiments to trigger starvation responses, SOC medium was switched to a poor medium used to induce sporulation in ascomycete yeasts (0.6 % potassium acetate, 0.02 % sorbitol (from a 2 % w/v stock solution), 40 mg/l adenine, 40 mg/l uracil, 20 mg/l histidine, 20 mg/l leucine, 20 mg/l tryptophan) (Kennedy *et al*., 2025a).

### Live-cell calcofluor white staining of septa and hyphal tips

A calcofluor solution (1.8 µl of CFW (fluorescent brightener 28, Sigma) was added to 1 ml of 0.1 M Phosphate buffer, pH 8, for a final concentration of (0·3 g/l). Before staining, spores were germinated for 24 hours in a solid, low-fluorescence, rich medium (SCD: 1 % succinic acid, 0.6 % sodium hydroxide, 0.5 % ammonium sulfate, 0.17 % yeast nitrogen base without amino acids or ammonium sulfate, 0.13 % amino acid dropout powder (complete), 2 % glucose, 2 % agar). Filaments were stained by directly applying the CFW solution to the plate surface containing mycelium as a monolayer using ∼50 µl per 1.8 cm x 1.8 cm area and 5 min incubation. To remove excess dye, the area exposed to CFW was rinsed by pipetting up and down 200 µl of distilled water and allowed to dry. The 1.8 cm x 1.8 cm area was cut from the agar plate and inverted to put the stained mycelium in contact with a thin microscope slide for fluorescent imaging (24 mm x 50 mm cover slip, Premiere, 29-118).

### Time-lapse microscopy and image processing

Microfluidics experiments were imaged in an automated Zeiss Observer Z1 microscope equipped with ZEN Pro software and temperature control (Zeiss). Images were acquired at a 12 min sampling rate with a 40X Zeiss EC Plan-Neofluar 40X 1.3 NA oil Ph 3 M27 immersion objective. Automated focusing was maintained throughout the experiments using Definite Focus 3.0. Images were registered using an AxioCam 712 monochrome as camera and an X-CITE XYLIS XT720S lamp (Excelitas Technologies) as light source. For fluorescence imaging of calcofluor white-stained mycelium, the following filter set was used: excitation filter FF01-504/12-25, dichroic mirror FF518 Di01 25×36, emission filter FF01 530/11-25. Phase contrast images were collected using ZEN Pro software, 2 × 2 binning, and exported in non-compressed 16-bit TIFF format. For processing, images were converted to double format and half-sized using MATLAB’s *imresize()* with “nearest” as interpolation method.

Concatenated phase-contrast micrographs depicting aligned fungal time series were obtained by using the centroids of masks, calculated using *regionprops()*, to automatically crop a square around the object of interest. The crop was placed in the middle of a numerical array composed of background pixels obtained from a randomized sample of the image background pixels. Images were automatically rotated so that the longest mask axis matched the x dimension of the last frame in the time series. Videos were generated by scaling and normalizing the raw images across the time series to minimize noise and flickering.

Image segmentation, tracking, and feature quantifications were performed on a Dual Intel Xeon Silver 4216 (2.1 GHz, 3.2 GHz Turbo, 16 C, 9.6 GT/s 2 UPI, 22 MB Cache, HT (100 W) equipped with an Nvidia Quadro RTX5000, 16 GB, 4 DP, VirtualLink (XX20T), 64 GB 4×16 GB DDR4 2933MHz RDIMM ECC memory and a 2 TB primary NVMe SSD.

### Time series statistical analysis

All functions are MATLAB. Statistical analyses treated each independent field of view in the microfluidic device as a biological replicate. Line plots indicated the average of biological replicates surrounded by shaded areas representing the 95 % confidence intervals. Box plots represented the median as the central mark, the 25^th^ and 75^th^ percentiles as the bottom and top limits of the box, and most extreme non-outlier values as whiskers. Differences between populations of biological replicates were evaluated using the Kolmogorov-Smirnov test *kstest2()*, with significance at p < 0.05. Scatter plots depicted R values calculated using *corrcoef()*. The function *isoutlier()* excluded outliers with default settings. Area was calculated directly by counting the total number of pixels in a mask and multiplying by the binning factor (2) and a pixel area of 0,03 µm^2^. Volume was calculated using the equivalent diameter *regionprops()* property, which computes the diameter of a circle with the same area as the mask. *regionprops()* also calculated perimeter, convex hull, eccentricity, and solidity. The Haralick properties pixel contrast, energy, correlation, and homogeneity were calculated as the average of *graycoprops()* using the *graycomatrix()* result as input, with offset set to [0 1; −1 1;−1 0;−1 −1]. Pixel intensity measurements such as mean phase contrast intensity, mean phase contrast intensity at cell periphery, and their STDV were calculated using the pixel values of phase contrast images (**S Fig 4** legend defines morphological and pixel texture metrics).

To calculate tip speed, the Euclidean distance between the centroids of consecutive tip masks, given by 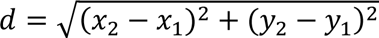, where x and y represent the coordinates, was divided by time **(Fig 5 B)**. Tip turning angle was calculated as 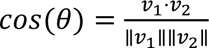, where v1 is the vector given by the centroids of the tip masks at time points 1 and 2, and v2 is the vector given by the centroids of the tip masks at time points 2 and 3, and *θ* is the angle between the vectors aligned to the origin **(Fig 5 B)**. Tip thickness was defined as the transversal area of the tip, approximated as a circle and calculated using a distance transform to define the maximum transversal radius of the tip mask **(S Fig 5 C)**. *k-means()*, *k* = 4, distance metric = correlation, was used to sort time series according to their temporal profiles.

### Data sets and retraining of segmentation models

To detect landmarks of filamentous growth, we trained Cellpose or Omnipose models to segment hyphae, tips, branching points, conidiophores, appressoria, and septa on phase-contrast images without the need for fluorescence labels. We reasoned that hyphal tips, branching points, appressoria, and conidiophores have a pixel structure amenable to the centroid-based pixel flows required for segmentation **(Fig 2 A-F; S Fig 2 E-K)**, while hyphae can be represented by skeletons fit for Omnipose **(Fig 2 G; S Fig 2 L)**. We created manually labeled uint16 phase images and masks as training datasets for each model, freely accessible at Dryad repository 0000.

Morphology-specific image segmentation models were obtained through iterative training on human-labeled datasets until reaching an average precision of 0.9 on validation datasets. AP was calculated for single masks by dividing the total true positive (TP) pixels by the sum of the total true positive (TP) pixels plus total false positive (FP) pixels plus total false negative (FN) pixels, or AP = TP / (TP + FP + FN) (Stringer *et al*., 2021). Septa detection models were trained on labels derived from fluorescence signals after CFW staining of living hyphae. We automatically produced masks for septa structures using thresholding, mask erosion, and dilation to cover the septa area **(S Fig. 2 P-R)**.

Cellpose models were trained using the command line: python -m cellpose --train --dir :\path_to_folders_with_images_and_masks\ --pretrained_model None --chan 0 --learning_rate 0.1 --weight_decay 0.0001 --n_epochs 5000 --mask_filter _cp_masks --use_gpu --min_train_masks 1 --diameter 0. Omnipose models were trained using the command line: omnipose --train --use_gpu --dir :\path_to_folders_with_images_and_masks\ --mask_filter _cp_masks --pretrained_model None --n_epochs 10000 --learning_rate 0.1 --diameter 0 --nchan 1 --nclasses 2 --verbose. All trained model weights were deposited in the DRYAD repository 0000 (**S Table 1**). Images were Cellpose-segmented using the command line: python -m cellpose --dir :\path_to_folders_with_images\ --pretrained_model :\path_to_folder_with_model\ --no_npy --cellprob_threshold 0.5 --flow_threshold 0.9 --use_gpu --save_tif --diameter 0 --look_one_level_down --verbose. Images were Omnipose-segmented using the command line: omnipose --dir :\path_to_folders_with_images_and_masks\ --use_gpu --pretrained_model None --nchan 1 --nclasses 2 --verbose --save_tif --look_one_level_down --no_npy --img_filter Phase3_000.

### Generative frame interpolation for tip tracking

Frame Interpolation for Large Motion (FILM) (Reda *et al*., 2022) is a generative model originally designed for interpolation of video sequences using a scale-agnostic architecture that extracts multi-scale features and shares convolution weights across scales to generalize motion interpolation. FILM calculates pixel-wise motion using a bidirectional flow estimator to capture forward and backward motion trained with L1 loss, perceptual loss, and style loss. Before FILM interpolation, all grayscale uint16 .tiff frames were converted to three-layered (RGB) 8-bit depth PNGs. FILM interpolation can be accessed without any coding skills using our Python package FILAI (see **Code and Data Availability** below). The Cellpose model Tip11, which extends the area detected as the hyphal tip, was trained on human-labeled real and interpolated images to ensure tip mask overlap tracking. Interpolated images were turned into grayscale, single-layered, 16-bit depth, uncompressed .tif files before Cellpose_FilaTip11 segmentation.

### Tip-guided Filament Tracking (TGFT)

**S Fig 2 J** provides a detailed schematic of tip-guided tracking of germling mycelial growth. TGFT was comparable to manual tracking, differing by 11 ± 2.3 % (n>3) when tracking total fungal biomass from a single spore. The TGTF algorithm has three stages:

1. Produce tip-tracks on interpolated image time series using an enlarged tip segmentation model: Using a segmentation model trained on examples of tips during crossings, branching, and other tip-tip or tip-filament interactions, an interpolated image time series is segmented to ensure tips can be tracked by mask overlap. The overlap is defined as the mode of the pixel indexes obtained after elementwise multiplying a skeletonized previous tip mask by the next timepoint tip masks.
2. Correct tip-tracks: To maximize the accuracy of tip-tracks, we implemented two quality control steps: (1) Tip-tracks should not have branching points, and (2) the difference in the turning angle of 2 consecutive tip masks cannot be more than 90 degrees.
3. Construct germling filament structure based on superimposing tip-tracks on stacked Omnipose segmentation: Omnipose masks for an entire time series are stacked along the time axis, and tip-tracks are used to “carve” pieces of the tensor corresponding to filaments. Each carved structure is connected to other carved pieces depending on their overlap with detections for spores, branching points, and crossings.

## Supporting information

Supplemental_Materials_Combined

## Code and Data Availability

The original MATLAB image analysis code for segmentation, tracking, time series visualization, generation of movies, computational alignment of cell micrographs, morphological quantifications, and automated statistical analyses is available in the repository https://github.com/MirandaLab/Tip_Guided_Filament_Tracking_TGFT. The Python version of the code for segmentation and tracking of fungal images has been released as an open-source package: https://pypi.org/project/filai/. A standalone FILM implementation for frame interpolation can be found at: https://github.com/MirandaLab/GEN_AI_Interpolation_Microscopy.

## Acknowledgements

This work was supported by the following grants awarded to OAM: R00GM135487 from the National Institute of General Medical Sciences of the National Institutes of Health, USA; DMS-2235451 from the National Science Foundation (NSF, USA); NSF DMS-2235451 and Simons Foundation MPS-NITMB-00005320 to the NSF-Simons National Institute for Theory and Mathematics in Biology (NITMB, USA), and the Research Capacity Fund (HATCH), project award no. NC02877-7002454 from the U.S. Department of Agriculture’s National Institute of Food and Agriculture. We thank Dr. YeonYee Oh (NC State University) for *V. dahliae* strains, Dr. Peter Balin-Kurti (NC State University) for *U. maydis* strains and Dr. Eduardo Caro (Duke University) for *C. neoformans* images. We are grateful to the North Carolina Department of Agriculture & Consumer Services (NCDA & CS) (contract number 25-025-4018), Southern Region Small Fruit Consortium, and the North Carolina Strawberry Association, for their support in conducting this study. We thank Dr. Lior Vered for data display feedback.

## References

Ahamed, A, and Vermette, P (2009). Effect of culture medium composition on Trichoderma reesei’s morphology and cellulase production. Bioresource Technology 100, 5979–5987.

Alonso, MF, Bain, JM, Erwig, LP, Brown, AJP, and Gow, NAR (2023). Fungal spore swelling and germination are restricted by the macrophage phagolysosome. Fungal Biology 127, 1291–1297.

Anderson, JG, Aryee, V, and Smith, JE (1978). Microcycle conidiation in Paecilomyces varioti. FEMS Microbiology Letters 3, 57–60.

Arroyo, FT, Moreno, J, García-Herdugo, G, Santos, B de los, Barrau, C, Porras, M, Blanco, C, and Romero, FM (2005). Ultrastructure of the early stages of Colletotrichum acutatum infection of strawberry tissues. Botany 83, 491–500.

Baltussen, TJH, Zoll, J, Verweij, PE, and Melchers, WJG (2019). Molecular Mechanisms of Conidial Germination in Aspergillus spp. Microbiology and Molecular Biology Reviews : MMBR 84, e00049–19. Print 2020 Feb 19.

Baranger, C, Fayeulle, A, and Le Goff, A (2020). Microfluidic monitoring of the growth of individual hyphae in confined environments. Royal Society Open Science 7, 191535.

Barry, DJ, Chan, C, and Williams, GA (2009). Morphological quantification of filamentous fungal development using membrane immobilization and automatic image analysis. Journal of Industrial Microbiology and Biotechnology 36, 787–787.

Boualem, K, Gervais, P, Cavin, J-F, and Waché, Y (2014). Production of conidia of Penicillium camemberti in liquid medium through microcycles of conidiation. Biotechnology Letters 36, 2239–2243.

Brunk, M, Sputh, S, Doose, S, van de Linde, S, and Terpitz, U (2018). HyphaTracker: An ImageJ toolbox for time-resolved analysis of spore germination in filamentous fungi. Scientific Reports 8, 605.

Cardini, A, Pellegrino, E, Del Dottore, E, Gamper, HA, Mazzolai, B, and Ercoli, L (2020). HyLength: a semi-automated digital image analysis tool for measuring the length of roots and fungal hyphae of dense mycelia. Mycorrhiza 30, 229–242.

Christiansen, EM, Yang, SJ, Ando, DM, Javaherian, A, Skibinski, G, Lipnick, S, Mount, E, O’Neil, A, Shah, K, Lee, AK, et al. (2018). PMC6309178; In Silico Labeling: Predicting Fluorescent Labels in Unlabeled Images. Cell 173, 792–803.e19.

Cutler, KJ, Stringer, C, Lo, TW, Rappez, L, Stroustrup, N, Peterson, SB, Wiggins, PA, and Mougous, JD (2022). Omnipose: a high-precision morphology-independent solution for bacterial cell segmentation. Nature Methods 19, 1438–1448.

Deising, HB, Werner, S, and Wernitz, M (2000). The role of fungal appressoriain plant infection. Microbes and Infection 2, 1631–1641.

Dikec, J, Olivier, A, Bobée, C, D’Angelo, Y, Catellier, R, David, P, Filaine, F, Herbert, S, Lalanne, Ch, Lalucque, H, et al. (2020). Hyphal network whole field imaging allows for accurate estimation of anastomosis rates and branching dynamics of the filamentous fungus Podospora anserina. Scientific Reports 10, 3131.

Edelstein, L (1982). The propagation of fungal colonies: a model for tissue growth. Journal of Theoretical Biology 98, 679–701.

d’Enfert, C (1997). Fungal Spore Germination: Insights from the Molecular Genetics ofAspergillus nidulansandNeurospora crassa. Fungal Genetics and Biology 21, 163–172.

Evangelisti, E, Turner, C, McDowell, A, Shenhav, L, Yunusov, T, Gavrin, A, Servante, EK, Quan, C, and Schornack, S (2021). Deep learning-based quantification of arbuscular mycorrhizal fungi in plant roots. The New Phytologist 232, 2207–2219.

Falk, T, Mai, D, Bensch, R, Çiçek, Ö, Abdulkadir, A, Marrakchi, Y, Böhm, A, Deubner, J, Jäckel, Z, Seiwald, K, et al. (2019). U-Net: deep learning for cell counting, detection, and morphometry. Nature Methods 16, 67–70.

Francisco, CS, Ma, X, Zwyssig, MM, McDonald, BA, and Palma-Guerrero, J (2019). Morphological changes in response to environmental stresses in the fungal plant pathogen Zymoseptoria tritici. Scientific Reports 9, 9642.

Gimeno, A, Stanley, CE, Ngamenie, Z, Hsung, M-H, Walder, F, Schmieder, SS, Bindschedler, S, Junier, P, Keller, B, and Vogelgsang, S (2021). A versatile microfluidic platform measures hyphal interactions between Fusarium graminearum and Clonostachys rosea in real-time. Communications Biology 4, 262.

Gonzalez, R, and Woods, R (2017). Digital Image Processing Global Edition, Harlow, UK: Pearson.

Grabka, R, d’Entremont, TW, Adams, SJ, Walker, AK, Tanney, JB, Abbasi, PA, and Ali, S (2022). Fungal Endophytes and Their Role in Agricultural Plant Protection against Pests and Pathogens. Plants (Basel, Switzerland) 11, 384. doi: 10.3390/plants11030384.

Hageage, GJ, and Harrington, BJ (1984). Use of Calcofluor White in Clinical Mycology. Laboratory Medicine 15, 109–112.

Hariharan, G, Rincón-Flórez, VA, Carvalhais, LC, Galea, VJ, and Akinsanmi, OA (2025). Infection Processes Differ Among Botrytis cinerea, Cladosporium cladosporioides and Neopestalotiopsis macadamiae in Macadamia Flowers. Plant Pathology 74, 2010–2023.

Heller, J, Meyer, AJ, and Tudzynski, P (2012). Redox-sensitive GFP2: use of the genetically encoded biosensor of the redox status in the filamentous fungus Botrytis cinerea. Mol Plant Pathol 13, 935–947.

Hopke, A, Mela, A, Ellett, F, Carter-House, D, Peña, JF, Stajich, JE, Altamirano, S, Lovett, B, Egan, M, Kale, S, et al. (2021). Crowdsourced analysis of fungal growth and branching on microfluidic platforms. PLOS ONE 16, 1–20.

Hung, J, Goodman, A, Ravel, D, Lopes, SCP, Rangel, GW, Nery, OA, Malleret, B, Nosten, F, Lacerda, MVG, Ferreira, MU, et al. (2020). Keras R-CNN: library for cell detection in biological images using deep neural networks. BMC Bioinformatics 21, 300–x.

Hung, PJ, Lee, PJ, Sabounchi, P, Aghdam, N, Lin, R, and Lee, LP (2005). A novel high aspect ratio microfluidic design to provide a stable and uniform microenvironment for cell growth in a high throughput mammalian cell culture array. Lab on a Chip 5, 44–48.

Inglis, IM, and Gray, AJ (2001). An Evaluation of Semiautomatic Approaches to Contour Segmentation Applied to Fungal Hyphae. Biometrics 57, 232–239.

Itani, A, Shida, Y, and Ogasawara, W (2023). A microfluidic device for simultaneous detection of enzyme secretion and elongation of a single hypha. Frontiers in Microbiology Volume 14–2023.

Jonge, R de, Esse, HP van, Maruthachalam, K, Bolton, MD, Santhanam, P, Saber, MK, Zhang, Z, Usami, T, Lievens, B, Subbarao, KV, et al. (2012). Tomato immune receptor Ve1 recognizes effector of multiple fungal pathogens uncovered by genome and RNA sequencing. Proceedings of the National Academy of Sciences 109, 5110–5115.

Jung, B, Kim, S, and Lee, J (2014). Microcyle conidiation in filamentous fungi. Mycobiology 42, 1–5.

Kämper, J, Kahmann, R, Bölker, M, Ma, L-J, Brefort, T, Saville, BJ, Banuett, F, Kronstad, JW, Gold, SE, Müller, O, et al. (2006). Insights from the genome of the biotrophic fungal plant pathogen Ustilago maydis. Nature 444, 97–101.

Kelliher, JM, Johnson, LYD, Robinson, AJ, Longley, R, Hanson, BT, Cailleau, G, Bindschedler, S, Junier, P, and Chain, PSG (2024). Fabricated devices for performing bacterial-fungal interaction experiments across scales. Frontiers in Microbiology Volume 15–2024.

Kennedy, T, Neupane, S, Merritt, B, and Argüello-Miranda, O (2025a). Imaging the Entire Sexual Life Cycle of the Budding Yeast Saccharomyces cerevisiae Using a Microfluidic Platform. Bio-Protocol 15, e5536.

Kennedy, T, Yalcinkaya, B, Ramakanth, S, Neupane, S, Tadic, N, Buchler, NE, and Argüello-Miranda, O (2025b). Deep learning-driven imaging of cell division and cell growth across an entire eukaryotic life cycle. Mol Biol Cell, mbcE25010009.

Koch, AL (1982). The Shape of the Hyphal Tips of Fungi, Microbiology Society 128(5), 947–951

Latunde-Dada, AO (2001). Colletotrichum: tales of forcible entry, stealth, transient confinement and breakout. Molecular Plant Pathology 2, 187–198.

Ledoux, C, Chapeland-Leclerc, F, Ruprich-Robert, G, Bobée, C, Lalanne, C, Herbert, É, and David, P (2022). Prediction and experimental evidence of the optimisation of the angular branching process in the thallus growth of Podospora anserina. Scientific Reports 12, 12351.

Lübbehüsen, TL, Nielsen, J, and McIntyre, M (2003). Characterization of the Mucor circinelloides life cycle by on-line image analysis. Journal of Applied Microbiology 95, 1152–1160.

Ma, H, Yang, J, Chen, X, Jiang, X, Su, Y, Qiao, S, and Zhong, G (2021). Deep convolutional neural network: a novel approach for the detection of Aspergillus fungi via stereomicroscopy. Journal of Microbiology (Seoul, Korea) 59, 563–572.

Madrigal, M, Moseley, AJ, Moseley, JC, and Dowell, JA (2025). HyPhy: a skeletonization-based approach for fungal network analysis. bioRxiv. 2025.09.11.675604

Mark, DF, Luke, LMH, Nick, SJ, and Lynne, B (2017). The Mycelium as a Network. Microbiology Spectrum 5, 10.1128/microbiolspec.funk-2017.

Martínez-Galicia, E, Enríquez, AFF, Puga, A, and Gutiérrez-Medina, B (2023). Analysis of the emerging physical network in young mycelia. Fungal Genetics and Biology 168, 103823.

Meritxell, R, Jesús, A, Salomon, B-G, Gerhard, HB, Michael, F, Ursula, F, Wilhelm, H, Alfredo, H-E, Jörg, K, Ulrich, K, et al. (2018). Fungal Morphogenesis, from the Polarized Growth of Hyphae to Complex Reproduction and Infection Structures. Microbiology and Molecular Biology Reviews 82, 10.1128/mmbr.00068-17.

Money, NP (2025). Physical forces supporting hyphal growth. Fungal Genetics and Biology 177, 103961.

Moore, D, Robson, GD, and Trinci, APJ (2020). 21st Century Guidebook to Fungi, Cambridge University Press.

Muñoz, A, Bertuzzi, M, Seidel, C, Thomson, D, Bignell, EM, and Read, ND (2021). Live-cell imaging of rapid calcium dynamics using fluorescent, genetically-encoded GCaMP probes with Aspergillus fumigatus. Fungal Genetics and Biology 151, 103470.

Newfeld, J, Ujimatsu, R, and Hiruma, K (2025). Uncovering the Host Range–Lifestyle Relationship in the Endophytic and Anthracnose Pathogenic Genus Colletotrichum. Microorganisms 13.

Pachitariu, M, and Stringer, C (2022). Cellpose 2.0: how to train your own model. Nature Methods 19, 1634–1641.

Picek, L, Šulc, M, Matas, J, Heilmann-Clausen, J, Jeppesen, TS, and Lind, E (2022). Automatic Fungi Recognition: Deep Learning Meets Mycology. Sensors (Basel, Switzerland) 22, 633.

Praetorius, J-P, Hitzler, SUJ, Gresnigt, MS, and Figge, MT (2025). Image-based quantification of Candida albicans filamentation and hyphal length using the open-source visual programming language JIPipe. FEMS Yeast Research 25, foaf011.

Prosser JI, Trinci APJ (1979). A model for hyphal growth and branching. J Gen Microbiol 111, 153–164.

Rabillé, H, Billoud, B, Tesson, B, Le Panse, S, Rolland, É, and Charrier, B (2019). The brown algal mode of tip growth: Keeping stress under control. PLOS Biology 17, e2005258.

Reda, FA, Kontkanen, J, Tabellion, E, Sun, D, Pantofaru, C, and Curless, B (2022). FILM: Frame Interpolation for Large Motion. ArXiv abs/2202.04901.

Richter, F, Bindschedler, S, Calonne-Salmon, M, Declerck, S, Junier, P, and Stanley, CE (2022). Fungi-on-a-Chip: microfluidic platforms for single-cell studies on fungi. FEMS Microbiology Reviews 46, fuac039.

Riquelme, M, Reynaga-Peña, CG, Gierz, G, and Bartnicki-García, S (1998). What Determines Growth Direction in Fungal Hyphae? Fungal Genetics and Biology 24, 101–109.

Runions, A, Fuhrer, M, Lane, B, Federl, P, Rolland-Lagan, A-G, and Prusinkiewicz, P (2005). Modeling and visualization of leaf venation patterns. ACM Trans Graph 24, 702–711.

Sánchez-Orellana, G, Casas-Flores, S, and Gutiérrez-Medina, B (2019). Automated, continuous video microscopy tracking of hyphal growth. Fungal Genetics and Biology 123, 25–32.

Schmoller, KM, Lanz, MC, Kim, J, Koivomagi, M, Qu, Y, Tang, C, Kukhtevich, IV, Schneider, R, Rudolf, F, Moreno, DF, et al. (2022). Whi5 is diluted and protein synthesis does not dramatically increase in pre-Start G1. Molecular Biology of the Cell 33, lt1-0029.

Seekles, SJ (2023). The breaking of fungal spore dormancy: A coordinated transition. PLOS Biology 21, 1–3.

Silva, DDD, Crous, PW, Ades, PK, Hyde, KD, and Taylor, PWJ (2017). Life styles of Colletotrichum species and implications for plant biosecurity. Fungal Biology Reviews 31, 155–168.

Sten, O, Dottore, ED, Pugno, N, and Mazzolai, B (2024). A ridge-based detection algorithm with filament overlap identification for 2D mycelium network analysis. Ecological Informatics 82, 102670.

Steyaert, JM, Weld, RJ, Mendoza-Mendoza, A, and Stewart, A (2010). Reproduction without sex: conidiation in the filamentous fungus Trichoderma. Microbiology (Reading) 156, 2887–2900.

Stringer, C, Wang, T, Michaelos, M, and Pachitariu, M (2021). Cellpose: a generalist algorithm for cellular segmentation. Nature Methods 18, 100–106.

Sveinsson Cepero N, Shadden SC (2024). SeqSeg: Learning Local Segments for Automatic Vascular Model Construction. Ann Biomed Eng 53, 158–179.

Tahir, MW, Zaidi, NA, Rao, AA, Blank, R, Vellekoop, MJ, and Lang, W (2018). A Fungus Spores Dataset and a Convolutional Neural Network Based Approach for Fungus Detection. IEEE Transactions on NanoBioscience 17, 281–290.

Tajbakhsh, N, Shin, JY, Gurudu, SR, Hurst, RT, Kendall, CB, Gotway, MB, and Jianming, L (2016). Convolutional Neural Networks for Medical Image Analysis: Full Training or Fine Tuning? IEEE Trans Med Imaging 35, 1299–1312.

Tero, A, Takagi, S, Saigusa, T, Ito, K, Bebber, DP, Fricker, MD, Yumiki, K, Kobayashi, R, and Nakagaki, T (2010). Rules for Biologically Inspired Adaptive Network Design. Science 327, 439–442.

Trinci, APJ (1974). A Study of the Kinetics of Hyphal Extension and Branch Initiation of Fungal Mycelia, Microbiology Society. 81(1):225-36 Journal of General Microbiology 81(1):225–36.

Ulzurrun, GV-D de, Baetens, JM, Bulcke, JV den, Lopez-Molina, C, Windt, ID, and Baets, BD (2015). Automated image-based analysis of spatio-temporal fungal dynamics. Fungal Genetics and Biology 84, 12–25.

Yadav, V, Sun, S, and Heitman, J (2021). Uniparental nuclear inheritance following bisexual mating in fungi. eLife 10, 10.7554/eLife.66234.

