## Supplemental_Materials_Combined for "Deep learning-enabled tracking of fungal life cycles reveals size regulation during dormancy-proliferation transitions"

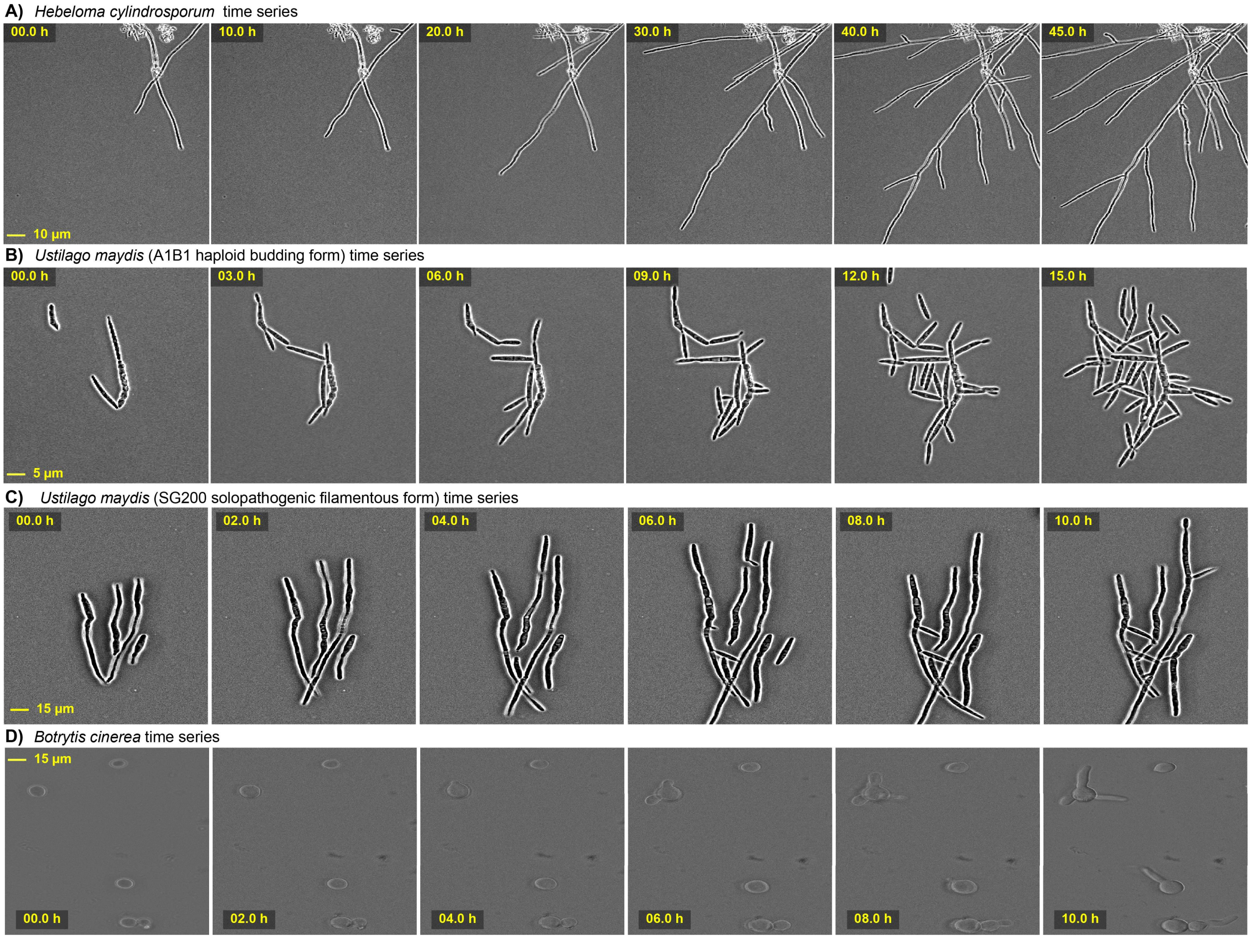


**Supplemental Figure 1. Live time-lapse microscopy of fungal spore germination and proliferative growth in high-aspect-ratio microfluidic devices. (A-D)** Representative phase-contrast image series illustrating spore germination or hyphal growth for evolutionarily distant pathogenic fungal species. **(A)** The ectomycorrhizal basidiomycete *Hebeloma cylindrosporum* during apical growth. **(B)** The corn pathogen *Ustilago maydis A1B1* in sporidia or budding form. **(C)** The solopathogenic strain *Ustilago maydis SG200* during filamentous growth. **(D)** The wheat pathogen *Botrytis cirenea* conidia during germination.

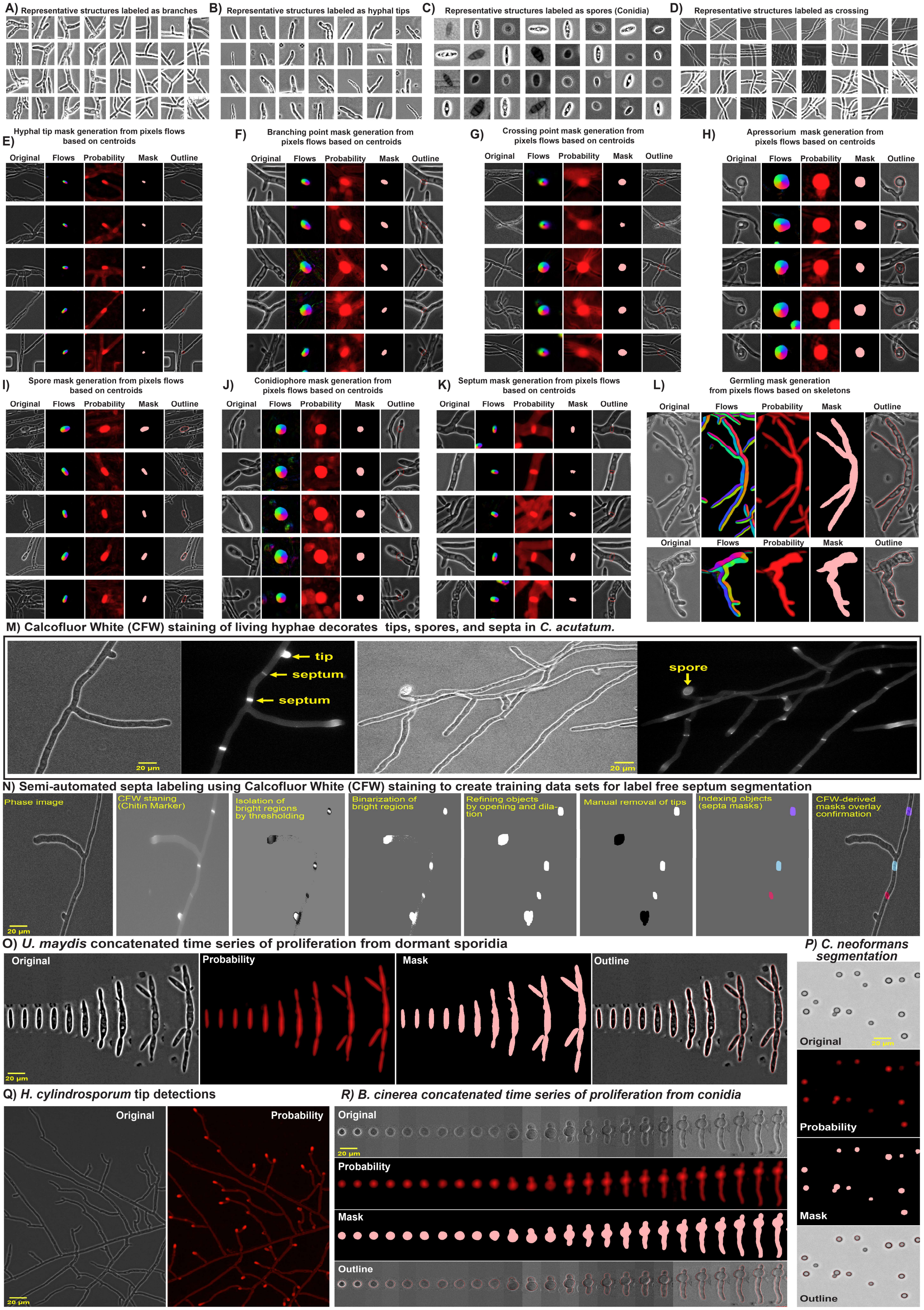

A) Representative structures labeled as branches
B) Representative structures labeled as hyphal tips
C) Representative structures labeled as spores (Conidia)
D) Representative structures labeled as crossing
E) Hyphal tip mask generation from pixels flows based on centroids
Original
Flows
Probability
Mask
Outline
F) Branching point mask generation from pixels flows based on centroids
Original
Flows
Probability
Mask
Outline
G) Crossing point mask generation from pixels flows based on centroids
Original
Flows
Probability
Mask
Outline
H) Apressorium mask generation from pixels flows based on centroids
Original
Flows
Probability
Mask
Outline
I) Spore mask generation from pixels flows based on centroids
Original
Flows
Probability
Mask
Outline
J) Conidiophore mask generation from pixels flows based on centroids
Original
Flows
Probability
Mask
Outline
K) Septum mask generation from pixels flows based on centroids
Original
Flows
Probability
Mask
Outline
L) Germling mask generation from pixels flows based on skeletons
Original
Flows
Probability
Mask
Outline
Original
Flows
Probability
Mask
Outline
M) Calcofluor White (CFW) staining of living hyphae decorates tips, spores, and septa in *C. acutatum.*
20 µm
tip
septum
septum
20 µm
spore
N) Semi-automated septa labeling using Calcofluor White (CFW) staining to create training data sets for label free septum segmentation
Phase image
20 µm
CFW staning (Chitin Marker)
Isolation of bright regions by thresholding
Binarization of bright regions
Refining objects by opening and dila-tion
Manual removal of tips
Indexing objects (septa masks)
CFW-derived masks overlay confirmation
O) *U. maydis* concatenated time series of proliferation from dormant sporidia
Original
20 µm
Probability
Mask
Outline
P) *C. neoformans segmentation*
Original
20 µm
Probability
Mask
Outline
Q) *H. cylindrosporum* tip detections
Original
20 µm
Probability
R) *B. cinerea concatenated time series of proliferation from conidia*
Original
20 µm
Probability
Mask
Outline

**Supplemental Figure 2. Label-free ensemble detection of fungal morphological features combining Cellpose and Omnipose models.** **(A-D)** Representative image mosaics of features emphasized in the datasets used to train Cellpose segmentation models. **(E-K)** Representative centroid-based Cellpose-segmented morphological features processed from phase contrast (original) as judged by pixel flows (Flows), single-pixel probability (Probability), mask, and mask outline overlaid on phase contrast (Outline): **(E)** hyphal tips, **(F)** branching points, **(G)** hyphal crossings, **(H)** appressorium, **(I)** conidia, **(J)** conidiophores, and **(K)** Septa. **(L)** Representative skeleton-based Omnipose_FilaSeg_5-segmented morphological features processed from phase contrast (original) as judged by pixel flows (Flows), single-pixel probability (Probability), mask, and mask outline overlaid on phase contrast (Outline): top, *V. dahliae* germling; bottom, *N. rosae* germling. **(M)** Representative calcofluor white (CFW) staining of living hyphae showing the co-staining of septa with hyphal tips and germinated spores. Left: phase-contrast images, right: fluorescent CFW images. **(N)** Image processing workflow to leverage CFW staining of living hyphal filaments to produce the labeled phase-contrast images for training CFW-free septa detection algorithms. Left to right: Original phase-contrast image, corresponding CFW staining, isolate regions of interest using a threshold algorithm based on the median pixel values of the image highlighting septa and tips, binarization of regions of interest, refinement of regions of interest using opening and dilation MATLAB operations, manual removal of non-septa objects, instance indexing of the resulting masks (i.e., each septum mask receives a different index value), overlay of the indexed septa masks and phase image which was used to train a Cellpose segmentation model. **(O)** Representative computationally aligned phase-contrast image series illustrating sporidia proliferation in *Ustilago maydis A1B1* as detected by single-pixel probability, segmented masks, and outlines defined by the Omnipose model Omnipose_FilaSeg_5. **(P)** Representative detections of *C. neoformans* cells as detected by single-pixel probability, segmented masks, and outlines defined by the Omnipose model Omnipose_FilaSeg_5. **(Q)** Representative detections of *H. cylindrosporum* tips as detected by single-pixel probability defined by the Cellpose model Cellpose_FilaTip_11. **(R)** Representative computationally aligned phase-contrast image series illustrating spore proliferation in *Botrytis cinerea* as detected by single-pixel probability, segmented masks, and outlines defined by the Omnipose model Omnipose_FilaSeg_5.

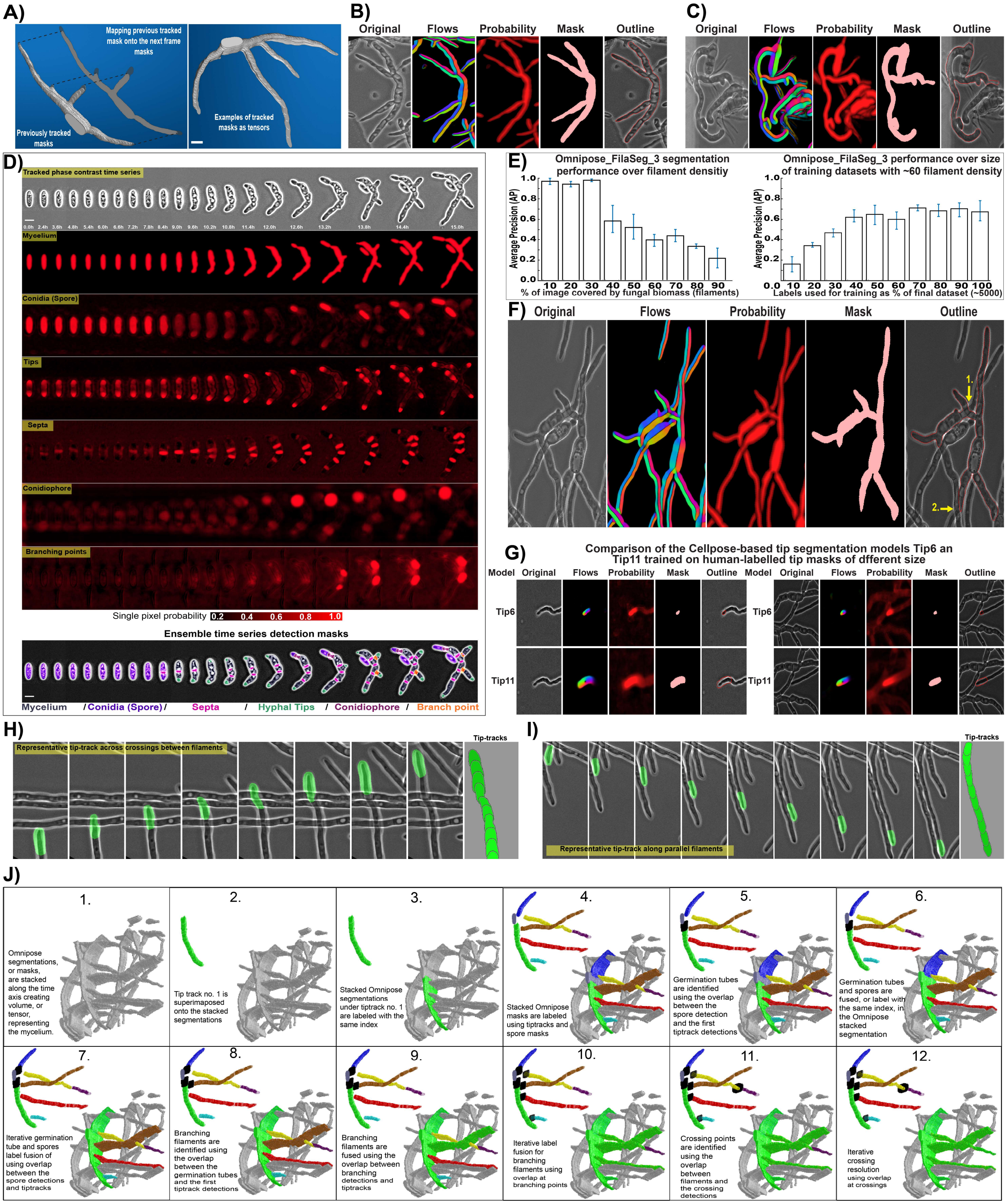


**Supplemental Figure 3. Mycelial network formation tracking using Tip-Guided Filament Tracking (TGFT).** **(A)** Conceptual schematic of the initial Omnipose tracking algorithm using mask overlap. Segmented hyphal masks are propagated across time by mapping prior masks onto the next frames. **(B-C)** Representative skeleton-based Omnipose_FilaSeg_5 segmented morphological features processed from phase contrast images (original) as judged by pixel flows (Flows), single-pixel probability (Probability), mask, and mask outline overlaid on phase contrast (Outline): **(B)** *V. dahliae* germling, **(C)** *N. rosae*

germling. **(D)** Germling tracking by mask overlap with ensemble segmentation. Top row: computationally aligned phase-contrast image sequence showing conidial germination and hyphal growth over ~15.0 h. Subsequent rows show per-feature model outputs as single-pixel probability heatmaps (intensity scaled from low to high probability) for mycelium, conidia (spores), tips, septa, conidiophores, and branching points, respectively. Bottom multicolored panel: ensemble time series integrating all feature-specific detections. **(E)** Bar plots showing (left) the performance of the Omnipose segmentation model Omnipose_FilaSeg_3, judged as Average Precision (AP), on images with different filament densities and (right) the performance of the model on images with ~ 60 % biomass coverage after increasing the number of human-labeled training examples. Bar plots = average plus standard deviation, n = 3. **(F)** Representative skeleton-based Omnipose_FilaSeg_5-segmented *C. acutatum* germling processed from phase contrast (original) as judged by pixel flows (Flows), single-pixel probability (Probability), mask, and mask outline overlaid on phase contrast showing the errors in the assignment of the masks due to crossings. **(G)** Comparison of Cellpose segmented tip masks processed from phase contrast (original) as judged by pixel flows (Flows), single-pixel probability (Probability), mask, and mask outline overlaid on phase contrast (Outline) showing the differences in the area detected as tip by (top) the segmentation model Cellpose_FilaTip_6 and (bottom) the segmentation model Cellpose_Fila_Tip11, which was trained to enlarge the area detected as tip. **(H-I)** Concatenated micrographs of representative *C. acutatum* tips during germination showing tip masks (green) and tip-tracks (last panel) across **(H)** crossings and **(I)** alongside another filament. **(J)** Schematic of a tip-track-based fungal mycelium tracking algorithm:

**(1)** Each frame in a video is segmented using a trained Omnipose model and segmentations are stacked along the time axis into a three-dimensional tensor representing the mycelium growth.

**(2)** The tip-track for tip number one (green) is overlaid on the tensor created by the stacked segmentations.

**(3)** The Omnipose segmentations that fall under the tip-track are given the same index (color) as the tip-track.

**(4)** The tip-tracks sequentially label the Omnipose segmentations until all tip-tracks are mapped onto the tensor, including the spore detections.

**(5)** The germination tubes are identified as tip-tracks that overlap with spore detections; the overlap point is indicated by a black area.

**(6)** The indexes of the spore and the first germination tube are replaced by a single index, fusing the tracked filament and spore as one index.

**(7)** Germination tubes are sequentially fused by index replacement until all tip-tracks originating in spores are assigned.

**(8)** The branching points that initially overlap with the first time point of a tip-track are identified, the overlap point is indicated by a black area.

**(9)** The indexes of the filaments that overlap at branching points are replaced by a single index, fusing the tracked filaments as one index.

**(10)** Branching filaments are sequentially fused by index replacement until all filaments overlapping at branching points are assigned, producing a preliminary germling detection.

**(11)** The crossing points that overlap germling filaments are identified, the overlap point is indicated by a black area.

**(12)** To resolve crossings, tip-tracks overlapping with crossing points are evaluated so that the filaments are fused only if the resulting masks do not create new branching or extreme kinks. When all potential crossings are resolved, the germling is fully segmented.

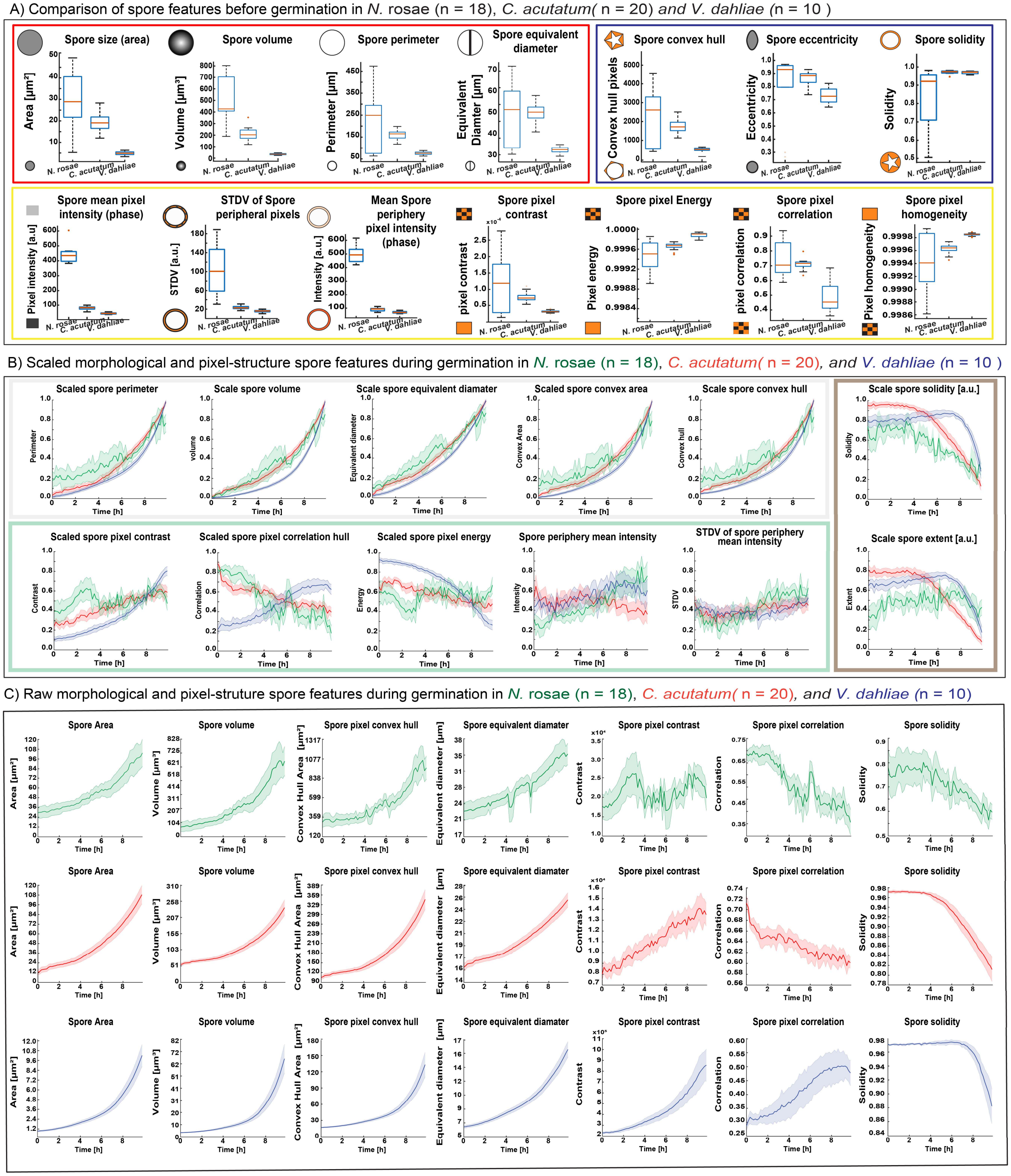


**Supplemental Figure 4. Morphological dynamics of the dormancy-germination transition differ across fungal species. (A)** Boxplot comparison of size- (orange), geometry- (blue), or pixel structure-associated (yellow) spore features across species based on spore masks. First row from left to right: **Area** (calculated as the sum of the pixels for each mask and multiplying by the binning factor (2) and a pixel area of 0,03 $\mu m^2$); **volume** (volume of a sphere with the same equivalent diameter as the spore mask); **perimeter** (distance around the boundary of the mask region); **equivalent diameter** (diameter of a circle with the same area as the region computed as sqrt(4*Area/pi)); **convex hull** (area of the smallest convex polygon that can contain the spore region); **eccentricity** (ratio of the distance between the foci of the spore and its major axis length, assuming the spore resembles an ellipse. The value is 0 for a circle and 1 for a line); **solidity** (proportion of the pixels in the convex hull that are also in the spore or Area/ConvexArea). Second row from left to right: **mean phase contrast intensity** (mean value of the pixels recorded in phase contrast imaging, which provide differences in refractivity); **standard deviation (STDV) of phase contrast intensity at cell periphery** (measures the complexity of the area around the spore wall, measured as the standard deviation of the spore periphery); **mean phase contrast intensity at cell periphery** (mean value of the pixels at the cell periphery recorded in phase contrast imaging, which provide differences in refractivity of the area around the spore wall); **contrast** (measures the intensity contrast between a pixel and its neighbors over the whole spore image; ranges between 0 for a constant image and the squared size of the gray levels covariance matrix minus one or $[size[GLCM,1]-1]^2$); **energy** (or uniformity, is the sum of squared pixel values in the GLCM, ranging from [0 1], 1 being a constant image); **correlation** (measures the correlation of each pixel to its neighbor over the whole image, where -1 and 1 correspond to a positively or negatively correlated image, respectively, and a constant image is NaN); **homogeneity** (closeness of the distribution of elements in the GLCM to the GLCM diagonal, ranging from 0 to 1, where 1 indicates a diagonal GLCM). **(B)** Average scaled morphological, pixel texture, and geometrical spore feature time series during germination in *N. rosae* ($n = 18$), *C. acutatum* ($n = 20$), and *V. dahliae* ($n = 10$). Line plots are shown in the same figure to compare overall kinetics. **(C)** Raw morphological, pixel texture, and geometrical spore feature time series during germination per species in *N. rosae* ($n = 18$), *C. acutatum* ($n = 20$), and *V. dahliae* ($n = 10$). Solid lines with shaded area = average ± 95% confidence intervals. Box plots display data from biological replicates ($n > 3$); central mark, median; box bottom and top limits, 25th and 75th percentiles; whiskers, most extreme non-outlier values; red crosses = outliers. Asterisks = $p > 0.05$, KS test, $n > 3$.

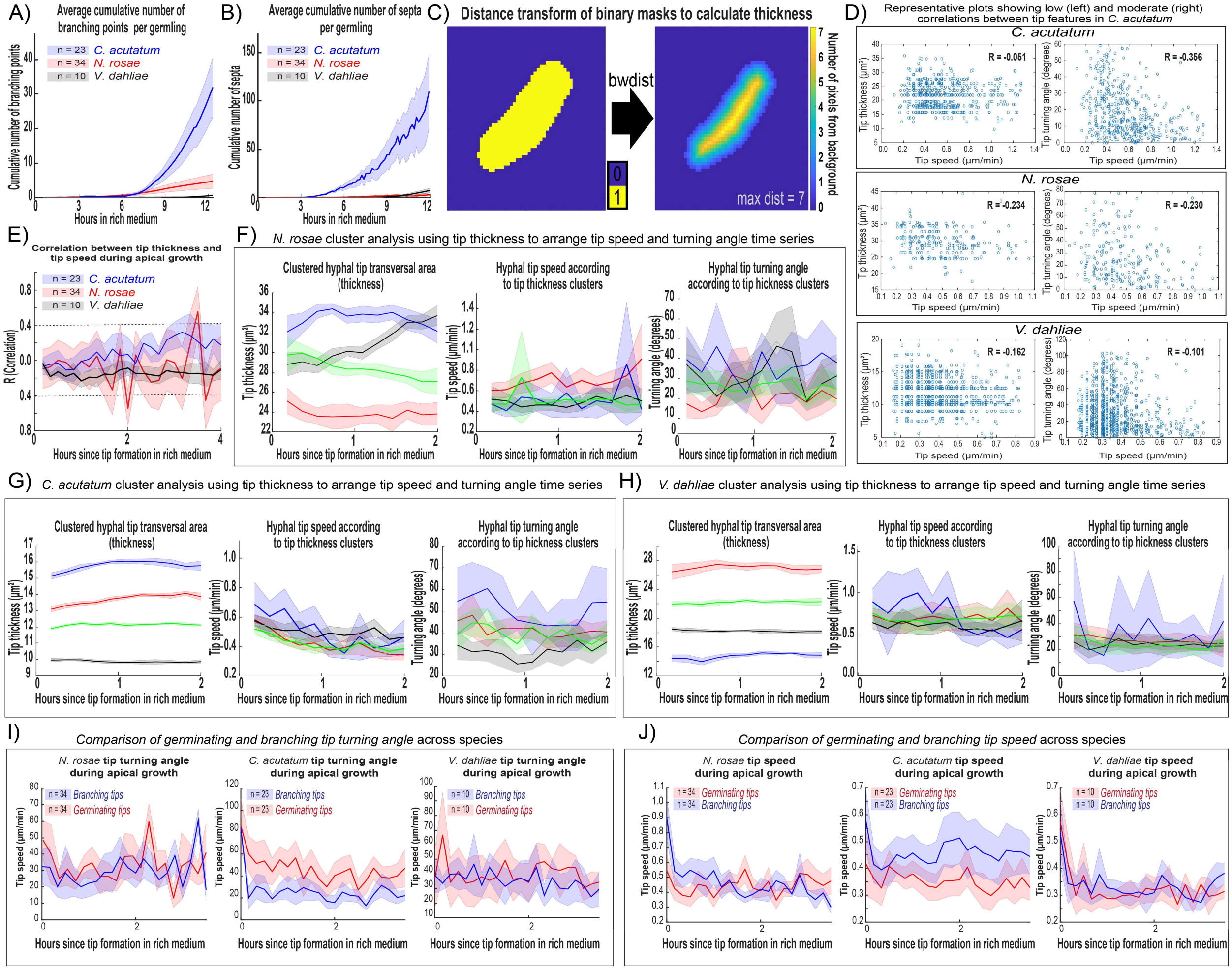


**Supplemental Figure 5. Morphodynamics during the germination-proliferation transition differ across fungal species.** **(A-B)** Line plot showing the mean cumulative number of **(A)** branching points or **(B)** septa per germling after 12 hours of exposure to rich medium. **(C)** Schematic depiction of the hyphal radius calculation, as the maximum value of a *bwdist()* distance transform, which is used to compute hyphal thickness assuming a circular transversal area. **(D)** Representative scattered plots between (left) tip thickness and tip speed and (right) tip turning angle and tip speed in *C. acutatum, N. rosae, and V. dahliae*. **(E)** Average time series correlations between tip thickness and tip speed angle during apical growth. **(F-H)** Average time series for morphodynamic tip features clustered according to hyphal thickness using *k*-means, $k = 4$, during apical growth in **(F)** *N. rosae*, **(G)** *C. acutatum*, and **(H)** *V. dahliae*. Hyphal thickness time series separated significantly through clustering (left); however, the clustering pattern was not recapitulated when hyphal speed (center) or turning angle (right) were plotted according to the thickness clusters. **(I–J)** Comparisons of average **(I)** tip turning angle and **(J)** tip speed time series during apical growth in (blue) branching or (red) germinating tips in *N. rosae* (left)*, C. acutatum* (center), and *V. dahliae* (right). Solid lines with shaded area = average ± 95 % confidence intervals; all $n > 3$. Dotted lines = 0.4 R boundaries.

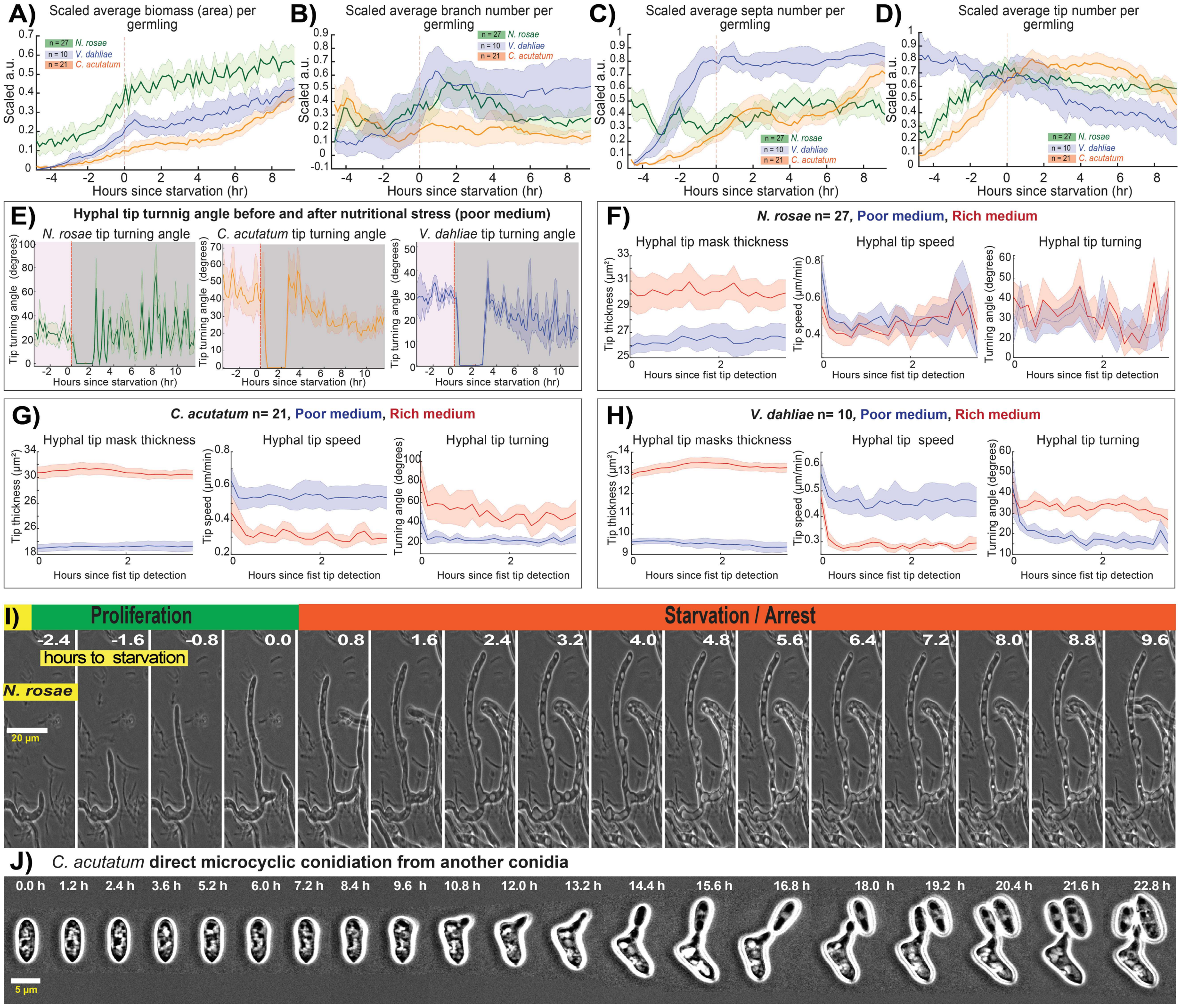


**Supplemental Figure 6. Hyphal thickness modulation and species-specific differentiation characterize the fungal proliferation-dormancy transition in response to nutritional stress. (A–D)** Scaled average time series of **(A)** biomass (calculated using area as a proxy for total biomass) and number of **(B)** branches, **(C)** septa, and **(D)** tips across species during the transition from rich to poor medium (dashed vertical line). **(E)** Quantification of hyphal tip turning angle during the transition from rich to nutrient-poor conditions in (left) *N. rosae*, (center) *C. acutatum*, and (right) *V. dahliae.* **(F-H)** Comparison of average tip thickness, speed, and turning angle during apical growth in tips born under (blue) poor or (red) rich medium in **(F)** *N. rosae,* **(G)** *C. acutatum*, and **(H)** *V. dahliae*; tip thickness is smaller in all tips born in poor medium. **(I)** Concatenated computationally aligned micrographs with a representative *N. rosae* tip that irreversibly arrests during the rich-to-poor media transition. **(J)** Concatenated computationally aligned micrographs of a representative *C. acutatum* microcyclic conidiation event in rich medium, where conidia directly produced other conidia rather than filamentous growth. Solid lines with shaded area = average ± 95 % confidence intervals; all $n > 3$.

**Supplemental table 1**. Summary of the segmentation models used in this study.

| Model Name | Architecture | Segmentation target | DRYAD file with data used for training |
| --- | --- | --- | --- |
| Omnipose_FilaSeg_5 | Omnipose | Hyphae, mycelium | Training_dataset_Omnipose_FilaSeg_5_model.zip |
| Cellpose_FilaApre_0 | Cellpose | Appressoria | Training_dataset_Cellpose_FilaApre_0_mode.zip |
| Cellpose_FilaBran_2 | Cellpose | Branching points | Training_dataset_Cellpose_FilaBran_2_model.zip |
| Cellpose_FilaConi_4 | Cellpose | Conidia (spores) | Training_dataset_Cellpose_FilaConi_4_mode.zip |
| Cellpose_FilaCross_2 | Cellpose | Crossing points | Training_dataset_Cellpose_FilaCross_2_model.zip |
| Cellpose_FilaPhore_2 | Cellpose | Conidiophores | Training_dataset_Cellpose_FilaPhore_2_model.zip |
| Cellpose_FilaSept_3 | Cellpose | Septa | Training_dataset_Cellpose_FilaSept_3_model.zip |
| Cellpose_FilaTip_6 | Cellpose | Hyphal tips (small area) | Training_dataset_Cellpose_FilaTip_6_model.zip |
| Cellpose_FilaTip_1 | Cellpose | Hyphal tips (large area) | Training_dataset_Cellpose_FilaTip_11_model.zip |

### Supplemental Videos:

**Supplemental Video 1**. Representative time-lapse phase-contrast imaging showing spore germination and proliferative hyphal growth in three pathogenic fungal species under isobaric flow of rich medium: *Colletotrichum acutatum*, *Verticillium dahliae*, *Neopestalotiopsis rosae*. Bottom labels = hours. See S Video 1.

**Supplemental Video 2**. Tip-track generation schematic. Left: Representative time-lapse phase-contrast imaging showing the contour of the segmented fungal tip. Right: progressive overlap of hyphal tip masks; top row: time series at a normal frame rate; bottom row: time series after 8 X FILM interpolation. The tip-track without interpolation (top, right) is broken into three segments because the frame rate did not allow for continuous tracking by mask overlap, whereas (bottom, right) the tip track is fully connected after segmentation of generatively interpolated images.

**Supplemental Video 3**. Representative Tip-Guided Filament Tracking (TGFT) of a germling from spore germination to filamentous growth including branching and crossing resolution. After tip-tracks are created for each tip, each frame is segmented using an Omnipose model, and the resulting masks are stacked through time to create a three-dimensional representation of mycelial growth (tensor). Tip-tracks are then mapped onto this tensor and used to sequentially assign a single index to each filament represented as a colored 3D volume. Germination tubes are identified by their overlap with spore detections, which can be produced by a spore-specific segmentation model. The spore and germination tubes indexes are merged to reconstruct a single emerging germling. Filaments connected through branching points are subsequently fused into continuous structures, producing preliminary germling detections. Finally, crossing points are analyzed and resolved using tip-track information to prevent biologically implausible branches or sharp kinks, resulting in a fully segmented and tracked fungal germling network. See **S Fig 3 J** for a stepwise explanation.

**Supplemental Video 4**. Representative time-lapse phase-contrast imaging showing quantification of the area occupied by a germling from spore germination to the beginning of filamentous growth in rich medium for *Colletotrichum acutatum*, *Verticillium dahliae*, and *Neopestalotiopsis rosae*.

Left: phase-contrast images, middle: Omnipose_FilaSeg_5 segmentations, right: line plot showing area over time calculated from the pixels occupied by the germling masks.

**Supplemental Video 5**. Representative time-lapse imaging showing: (left) phase-contrast time series with the contour of a segmented tip after exposure to starvation medium; (right) line plot showing area over time calculated as the area occupied by filament tips as identified by tip masks for *Colletotrichum acutatum*, *Verticillium dahliae*, and *Neopestalotiopsis rosae*. Tip area was approximated as a circle with a radius equal to the maximum value of a distance transform and scaled to allow for pattern comparison.
